# Zero-shot *de novo* design of covalent protein binders

**DOI:** 10.64898/2026.12.03.771211

**Authors:** Maggie Horst, Hongfei Chen, Sashank Iyer, Yisheng Zheng, Qingke Li, Pan Zhang, Lee Schnaider, Michael Grabe, Lei Wang, William F. DeGrado

**Affiliations:** Department of Pharmaceutical Chemistry & Cardiovascular Research Institute, University of California, San Francisco, CA 94158, USA; Helen Diller Family Comprehensive Cancer Center, University of California, San Francisco, CA 94158, USA; Institute of Multidisciplinary Research for Advanced Materials, Tohoku University, Sendai, Miyagi 980-8577, Japan

**Author notes:** These authors contributed equally (Maggie Horst, Hongfei Chen).

## Abstract

Proteins that form covalent bonds with their partners are a growing class of molecular probes and potential drugs. Established methods to engineer covalent protein binders generally first develop a noncovalent binder, then modify it by introducing reactive sidechains. However, the geometry of the noncovalent complex is not always conducive to conversion into a proximity-induced covalent binder. We instead first identify a potentially reactive sidechain on the receptor surface and then design a binder around the site. We illustrate the approach with the human epidermal growth factor receptor 2 (HER2), targeting Tyr112 on its extracellular domain. We form a virtual covalent bond between Tyr112 and a proximity-induced probe, fluorosulfate-L-tyrosine, around which we use computational *de novo* protein design to build a full protein binder. Molecular dynamics simulations are then used to assure the structural stability of the complex and the proximity of the reactive groups. The resulting *de novo* proteins bind reversibly to the HER2 with sub-micromolar affinity, and their fluorosulfate-L-tyrosine-containing versions selectively label HER2-overexpressing cancer cells.

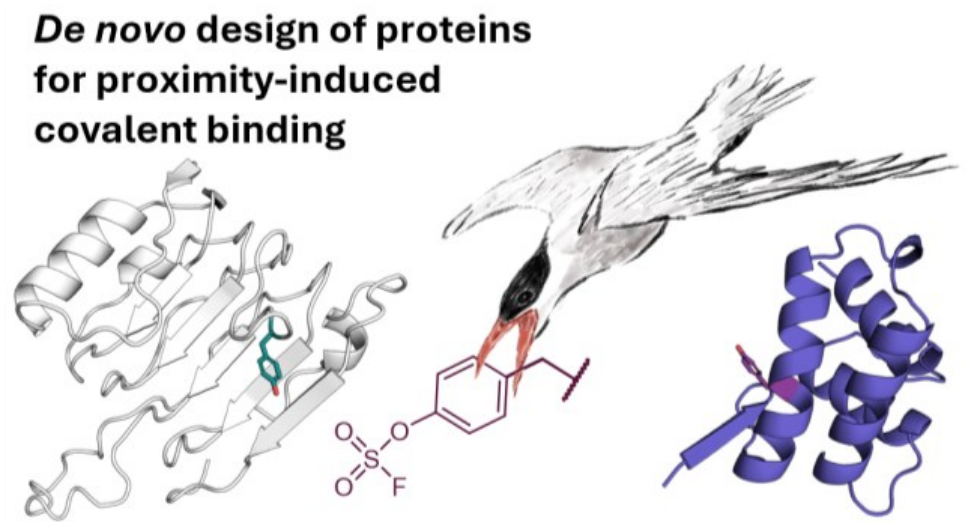

## INTRODUCTION

We introduce a molecular-structure informed workflow to design proteins that form targeted covalent crosslinks with other proteins. Small molecules or proteins that covalently bind proteins have become useful as both chemical tools for probing biology and as therapeutic modalities,^1–3^ but selectivity remains a limiting challenge for covalent binding strategies. Researchers have approached this problem by developing tight-binding antibodies, then introducing unnatural amino acids or crosslinkers capable of forming covalent linkages.^4^ Reactive groups have also been introduced into *de novo* design of noncovalent binders by rational modification, algorithm, or exhaustive screening.^5–7^ This linear, sequential workflow may present obstacles that cannot easily be overcome. For instance, the initial structure of non-covalent binding interfaces may be incompatible with the geometries necessary for reactivity, potentially limiting crosslinking efficiency and increasing needed experimental resources. Instead of targeting a particular protein by raising an antibody or a particular epitope by generative, hotspot-guided protein design, we instead sought to pinpoint a single nucleophilic atom on a single residue. We invert the problem by applying a chemistry-first approach that conditions binder design on the product structure of the desired covalent adduct with a specific target residue. Unlike library-screening approaches, this strategy guarantees localization of the binder to the desired epitope on the target protein. We develop an iterative optimization workflow, Templating Enabled by Repeated application of neural Networks (TERN), that jointly optimizes the sequence and structure of a protein binder, and we experiment with a single round of designs, which form covalent linkages to human epidermal growth factor receptor 2 (HER2).

Genetic incorporation of latent bioreactive unnatural amino acids (Uaas) has enabled the selective formation of proximity-enabled covalent bonds between proteins and their interacting biomolecules with limited background reactions.^8^ While many covalent labeling reactions target reduced cysteine residues, reagents that engage nucleophilic residues like lysine, histidine, and tyrosine greatly broaden the targetable subset of protein surface residues.^9,10^ For example, sulfur fluoride exchange (SuFEx) reactions with these residues can proceed at room temperature in the wet, complex, crowded milieu of the cell.^11,12^ The O-fluorosulfate ester of L-tyrosine (FSY) is less reactive for covalent bond formation than the corresponding phenylalanyl sulfonyl fluoride, making it ideal as a latent Uaa for proximity-enabled reactivity.^13^

To demonstrate our strategy, we chose to bind HER2, a transmembrane kinase receptor that is often overexpressed in breast, uterine, and gastric cancers where it contributes to cancer progression.^14–16^ Monoclonal antibodies against HER2 have validated it as an important therapeutic target.^17^ Previous attempts to crosslink HER2 at tyrosine 112 in its extracellular domain (ECD) by introducing a FSY residue into a nanobody were unsuccessful,^18^ so we targeted that residue as a challenging proof of concept for the *de novo* design of covalent protein binders (NovoCovs).

## COMPUTATIONAL DESIGN

We used two parallel approaches to generate initial poses for protein-protein interactions. We designed around a region of the HER2-ECD (PDB: 5MY6)^19^ that captured key binding epitopes. Our primary, covalent-modification-aware approach started from a conformer search of the disulfonate ester produced from SuFEx reaction between FSY and a tyrosine (Figs. 1a and S1), followed by DFT optimization. The resulting geometries were superimposed onto the target tyrosine; we advanced a conformer that projected the FSY beta-carbon the greatest distance from the target protein without steric clashes. We used RFdiffusion3^20^ to design backbones conditioned on HER2 structure and the targeted product geometry (Fig. 1b). Scaffolds were tested for designability^21^ (see SI), and on this basis two were advanced: one rich in beta-sheets and one primarily alpha-helical (Fig. 1c). To test our optimization workflow across scaffold design methods, we also deployed a BindCraft workflow for FSY-naïve structure backbone generation.^22^ We advanced a single alpha-helix rich BindCraft-derived scaffold and rationally installed FSY at the residue nearest to the targeted nucleophilic residue.

**Figure 1:**
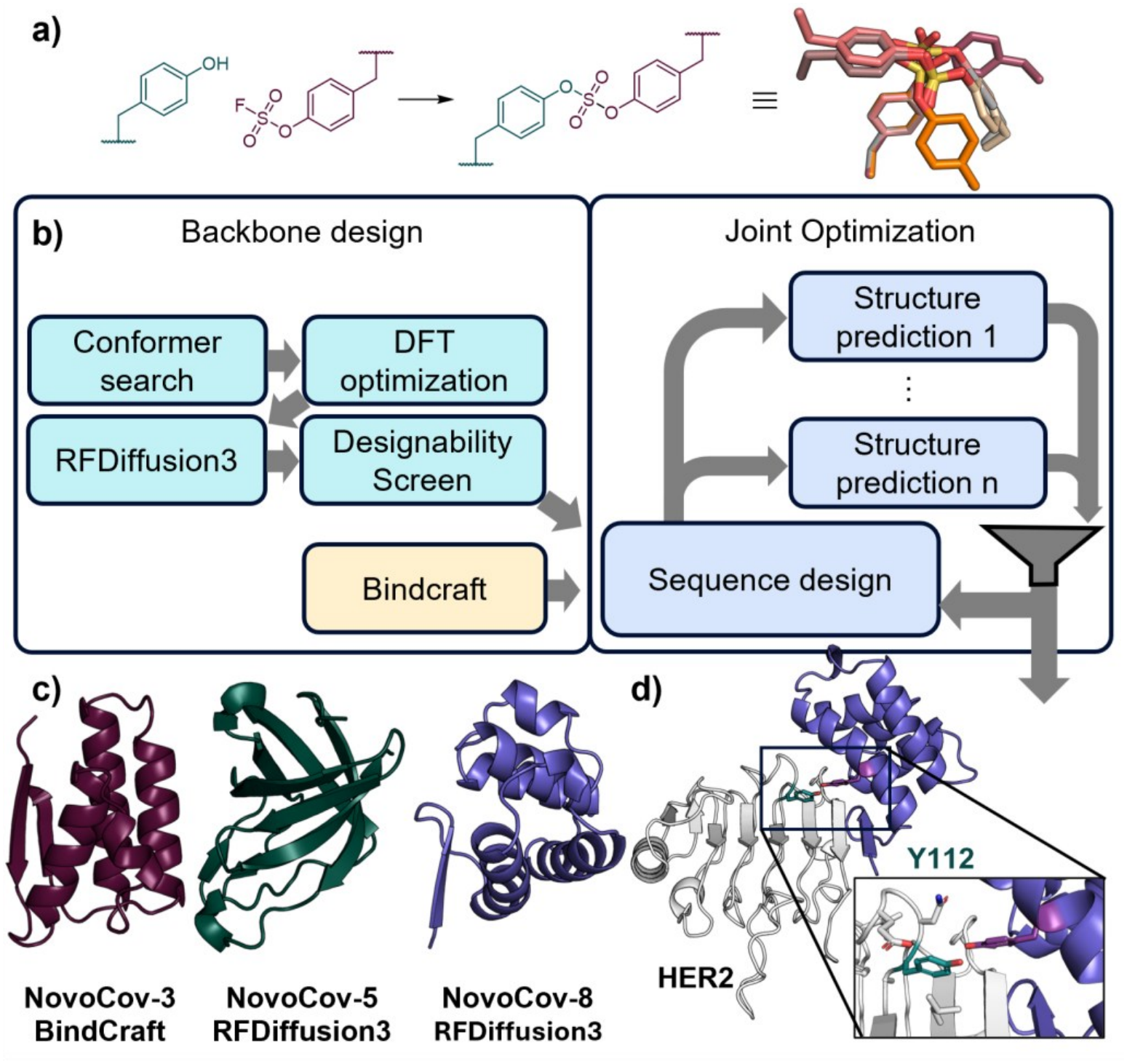
Computational design approaches for the covalent binding proteins described in this paper. **(a)** The targeted SuFEx reaction and product conformers. **(b)** The design workflow. **(c)** AlphaFold 3 predictions of three representative proteins tested, showing BindCraft (red) and RFDiffusion3-derived scaffolds (green and blue). **(d)** The binding interface between **Y-NovoCov-8** and HER2 (AlphaFold 3-predicted structure).

We developed a closed-loop workflow to jointly optimize protein structure and sequence. Kuhlman and co-workers recently showed that iterative sequence and structure prediction workflows can yield high affinity protein binders,^23^ and Polizzi and co-workers showed that iterative workflows can optimize proteins to tightly bind ligands.^24^ The TERN workflow is compatible with multiple additional proteins or ligands; TERN uses the strategy of multiple parallel structure predictions for each sequence^25–27^ to jointly optimize for features of structures predicted under different sets of constraints.

We applied this workflow to optimize NovoCovs starting from each of the three lead protein backbones. For each scaffold, we propagated ten generations: iterations between LASErMPNN sequence design and Boltz2^28^ structure prediction. We predict the structure of the complex between HER2 and our designed binders with an applied covalent constraint between the target tyrosine 112 and an FSY-surrogate tyrosine residue. In parallel, we also predict the structure of the complex without applied constraints (Fig. S2) to assure specific formation of a non-covalent complex prior to reaction that would promote a proximity-based reaction. Sequences were filtered using the results of both structure predictions, and the candidate sequence with the highest average ipTM score was advanced to the next generation (Fig. S3). We experimentally tested twelve resulting designs: **NovoCov-1-4** derived from the BindCraft scaffold, **NovoCov-5-7** derived from a first RFdiffusion3-generated scaffold, and **NovoCov-8-12** derived from a second RFdiffusion3-generated scaffold (Fig. 1d). We can understand these proteins in terms of simple chemical features using retrostructural analysis (Fig. S4).^29^

## EXPERIMENTAL CHARACTERIZATION

Expression constructs encoding each designed protein were transformed into *E. coli*, and an FSY-specific orthogonal tRNA/aminoacyl-tRNA-synthetase pair was used to incorporate FSY at the designed positions through amber suppression (Fig. S5).^9^ **NovoCov-3** and **NovoCov-8-12** (6 of 12 designs) expressed well and were subjected to further experimental characterization. **NovoCov-1-2** and **NovoCov-4-7** were recalcitrant to expression or purification. FSY incorporation was validated by intact-protein mass spectrometry (Fig. S6).

Purified NovoCovs were incubated with the HER2-ECD in phosphate-buffered saline for 16 hours at 37 °C. Reaction mixtures were separated by gel electrophoresis, and western blotted using an anti-His antibody to detect the C-terminal His6 tags on the designed NovoCovs (Fig. 2A). All six purified NovoCovs exhibited detectable crosslinking, with **NovoCov-8** showing the greatest extent of crosslinking (Fig. 2B). To examine the relationship between noncovalent binding and FSY-mediated crosslinking, we generated tyrosine-substituted variants **Y-NovoCov-3**,**8-12**, replacing FSY with tyrosine in each binder. As expected, no crosslink to the HER2-ECD was detected for the **Y-NovoCov-8** (Fig. 2c). Binding affinity of these Y-binders to HER2-ECD was measured by enzyme-linked immunosorbent assays (Fig. 2d). Three of the six Y-NovoCovs had sub-micromolar binding affinities, with the tightest binder having an apparent K_d_ of 253 nM. Interestingly, experimentally measured binding affinity for the tyrosine variants did not directly correlate with the crosslinking fractions of the corresponding FYS-containing NovoCovs (Fig. S7). To determine reaction kinetics, we incubated **NovoCov-8** with the HER2-ECD for 0 to 32 hrs and quantified crosslink formation samples by western blotting (Fig. 2e). Using the binding affinity determined for Y-NovoCov-8, we fit the **NovoCov-8** crosslinking data with a first order model, calculating a rate constant of 0.119 h^-1^ (Fig. 2f, see SI).

**Figure 2:**
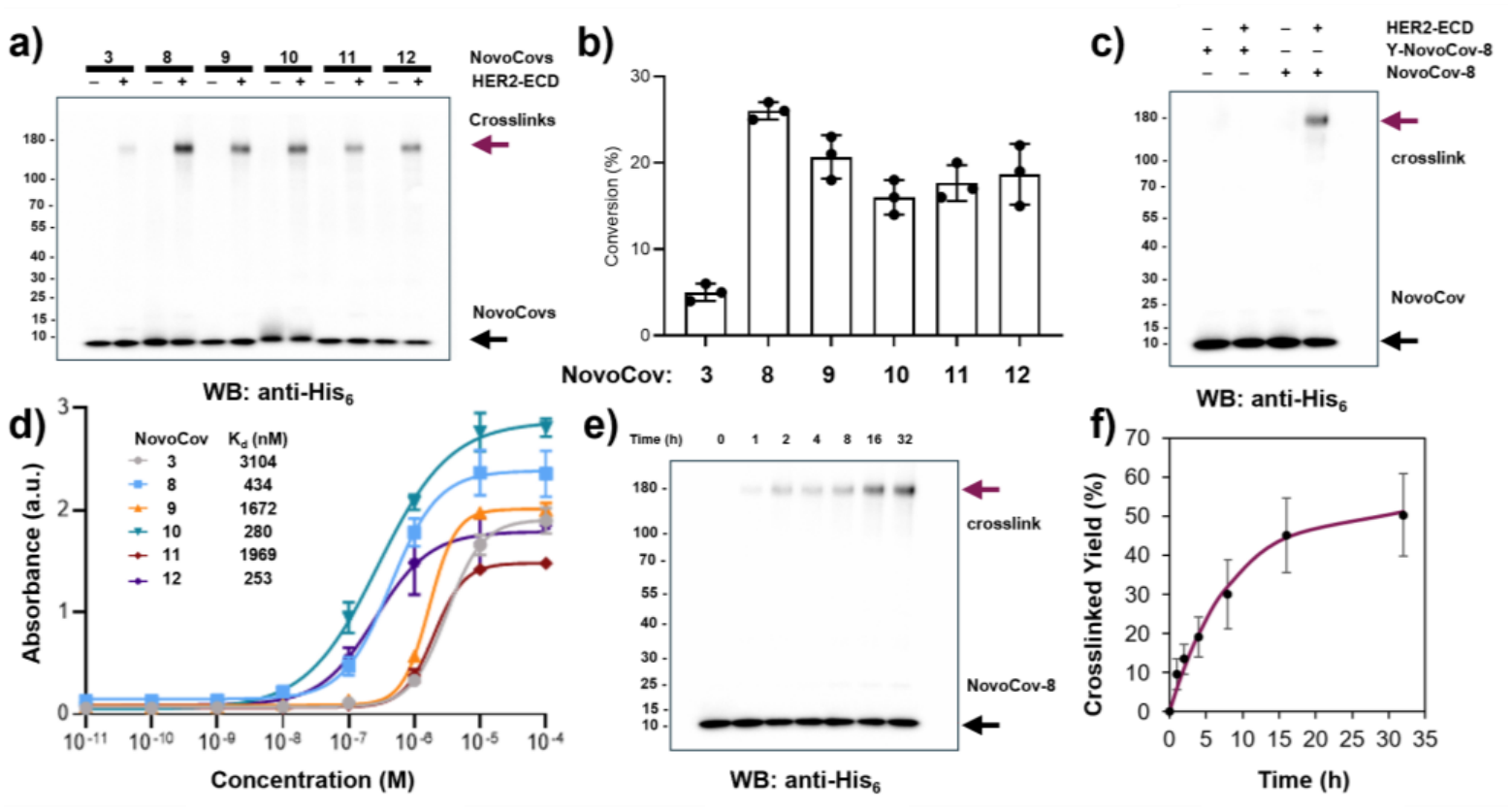
In vitro studies on NovoCov crosslinking and binding. **(a)** Western blot (WB) showing crosslinking reactions between HER2-ECD (96 kDa) and **NovoCov-3**,**8-12** (11 kDa). **(b)** Quantification of crosslinking conversion, determined from WBs (a). Data are presented as mean ± s.d., n = 3 independent reactions. **(c)** WB showing the result of HER2-ECD incubation with **Y-NovoCov-8** or **NovoCov-8. (d)** Enzyme-linked immunosorbent assay OD curves showing the binding between the HER2-ECD and **Y-NovoCovs-3**,**8-12**. Data are presented as mean ± s.d., n = 3 technical replicates. **(e)** WB analysis of the time course of crosslinking between the HER2-ECD and **NovoCov-8. (f)** Quantification of the crosslinking rate, as determined in (e), between the HER2-ECD and **NovoCov-8**. Data are presented as mean ± s.d., n = 3 independent reactions.

## CELL SURFACE LABELING EXPERIMENTS

Covalent binder design is constrained by the risk of off-target binding to life’s cornucopia of biomacromolecules.^13^ To test whether **NovoCov-8** is a selective covalent binder for HER2, we incubated Cy3-labeled **NovoCov-8** or **Y-NovoCov-8** with SKOV3 ovarian cancer cells, which robustly express HER2 at high levels, and MDA-MB-231 breast cancer cells, which express HER2 at low levels.^30^ After washing, cell fluorescence intensity was measured by flow cytometry (Fig. 3a). **NovoCov-8** produced significantly greater mean fluorescence intensity than **Y-NovoCov-8** in SKOV3 cells but not in MDA-MB-231 cells, consistent with warhead-dependent retention on HER2-overexpressing cells (Fig. 3b). Confocal imaging of confluent SKOV3 cells incubated with Cy3-labeled **NovoCov-8** or **Y-NovoCov-8** for 3 hours revealed cell surface-labelling and internalization with **NovoCov-8**, but not with the **Y-NovoCov-8** control (Fig. 3c). Western blot analysis of SKOV3 cells incubated with **NovoCov-8, Y-NovoCov-8**, or buffer for 3 hours, then lysed and denatured, revealed concentration-dependent formation of **NovoCov-8**-HER2 crosslinks (Fig. 3d). These results support binding of and crosslinking to HER2 by the designed **NovoCov-8** and selective retention on HER2 overexpressing cells.

**Figure 3:**
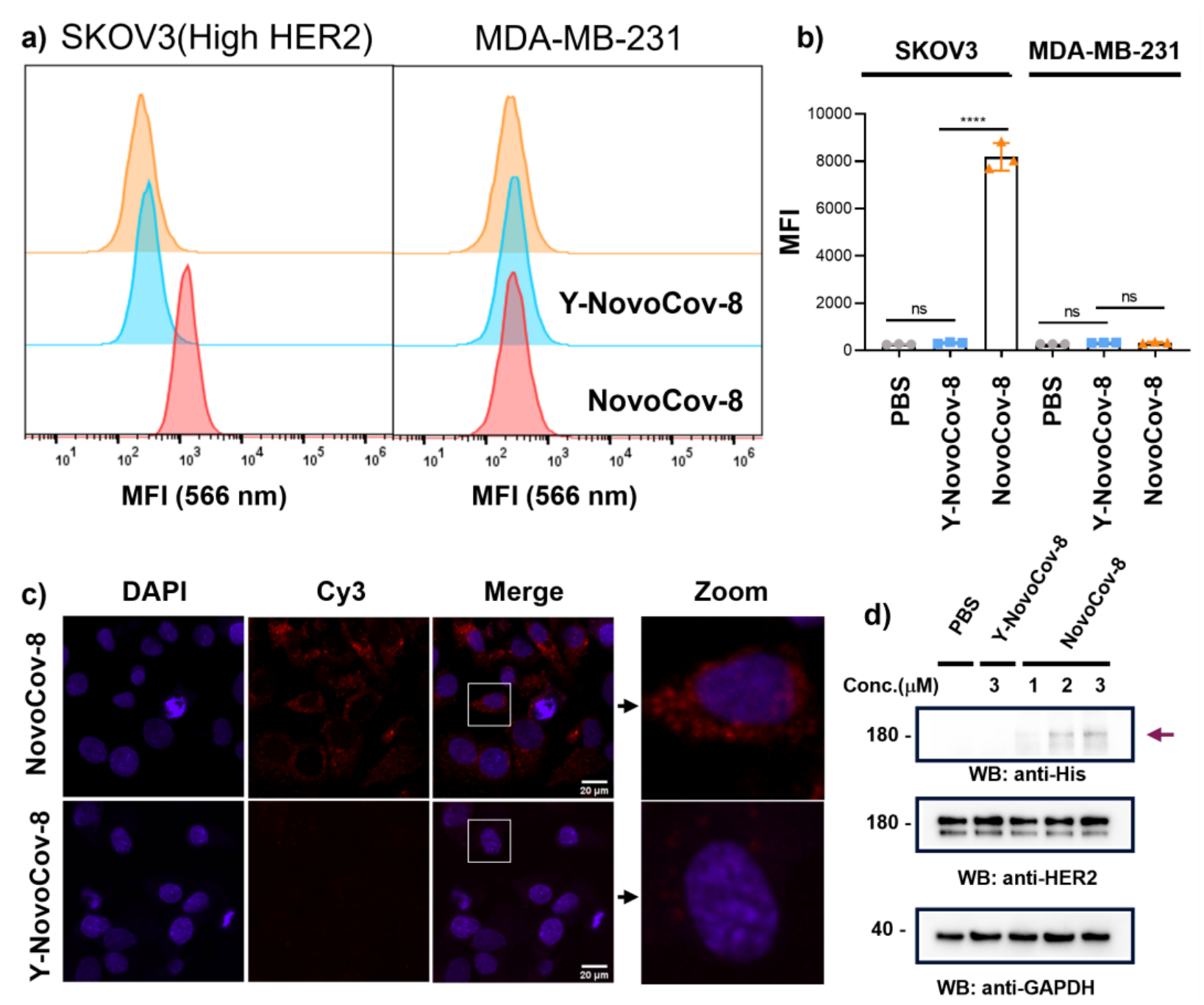
Cell surface labeling with **NovoCov-8**. (**a)** Flow cytometric analysis of SKOV3 (HER2 overexpressing) and MDA-MB-231 cells incubated with Cy3-labeled **NovoCov-8** or **Y-NovoCov-8** and subsequently washed. (**b)** Quantification of total fluorescence intensity from the flow cytometry data in (a) for cells incubated with Cy3-labeled NovoCov-8 or Y-NovoCov-8. **(c)** Confocal images of SKOV3 cells after 3 hours incubation with Cy3-labeled **NovoCov-8** and **Y-NovoCov-8**, followed by washing and DAPI staining. **(d)** WBs with anti-HER2, anti-His_6_, and anti-GAPDH antibodies following gel electrophoresis of crude cell lysate from SKOV3 cells subjected to PBS, **Y-NovoCov-8**, or **NovoCov-8**.

## MOLECULAR DYNAMIC SIMULATIONS

Protein binder and HER2 complexes were simulated by classical molecular dynamics to better understand how proximity-enhanced chemical reactivity was influenced by global protein stability and local conformational ensembles around the reactive FSY. Complexes of HER2 with **NovoCov-8-12** were simulated for three replicates of one microsecond (Section S4). We observed near attack conformations (NACs) in between 0.05 and 0.57% of frames (Fig. 4a), indicating that **NovoCov8-12** can all suitably position FSY for nucleophilic substitution by tyrosine. We found that binder RMSD explained 39% of the variance in experimentally determined crosslinking (Fig. S8A). RMSD correlates more strongly with extent of NovoCov crosslinking than with binding affinity (Fig. S8B). These results suggest that the pose of the noncovalent complex is sufficiently close to the reactive state that interfacial RMSD can predict reactivity. Unlike in a previous study that predicted SuFEx reactivity between a lysine nucleophile and aryl sulfonyl fluoride electrophile,^31^ we did not find that the most reactive protein had the largest fraction of NAC frames (Fig. S9), perhaps because the complexes studied here had a more rotationally constrained nucleophile and a less hydrated interface.

**Figure 4:**
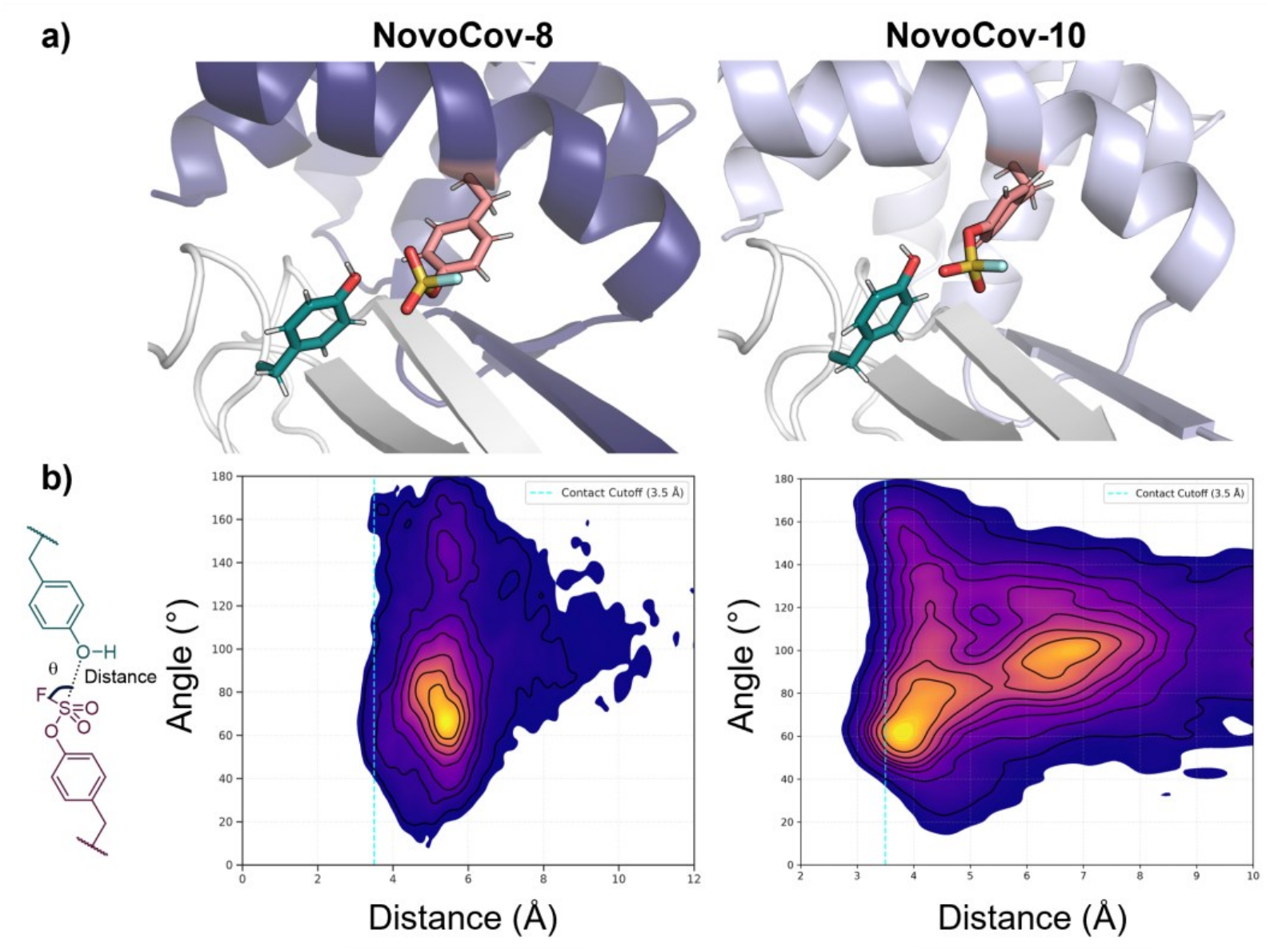
Molecular simulation probes the attack geometry of the FSY warhead and the target tyrosine. **(a)** Simulations reveal near attack conformations for **NovoCov-8** and **NovoCov-10. (b)** Sampled FSY-tyrosine geometries do not predict reactivity.

## CONCLUSIONS

We developed a workflow for iterative protein design that allows covalent engagement, with atomic accuracy, of a specified amino acid on a protein surface. We anticipate that the ability to design covalent bonds between specified atoms on proteins will be useful for probes, therapeutics, and even to assemble durable supramolecular architectures across many protomers^32^. Our workflow (https://github.com/degrado-lab/tern) may be particularly advantageous for problems requiring joint optimization across multiple states or constraint spaces like covalent binder design, design with non-canonical amino acids, or design of switches. We applied this workflow to the design of covalent binders against Tyr112 on HER2. All six of twelve designed proteins that express show crosslinking to HER2. This success rate is high compared to *de novo* designs strategies that target HER2 noncovalently^33^ or workflows for covalently targeting other proteins^5^. **NovoCov-8** selectively labels the surface of HER2-overexpressing cancer cells. Molecular dynamics simulations reveal that the stability of HER2-NovoCov complex is correlated with crosslinked product yield. Nonetheless, crosslinking proceeded slowly, and NovoCov-8 only achieved 26% conversion in 16 hours. We anticipate that substrate-assisted^34^ or binder-assisted^35^ reaction acceleration could further improve the kinetics and conversion of targeted crosslinking. We also look forward to further application of multistate design strategies for covalent protein binders, such as weighted multistate design for the Michaelis complex, the transition state, and the product.

## ASSOCIATED CONTENT

Detailed descriptions of protein sequences, protein purification and characterization, cell labeling and imaging studies, and computational details.

## Author Contributions

The manuscript was written through contributions of all authors. All authors have given approval to the final version of the manuscript. ‡These authors contributed equally.

## Notes

L. W. is a Scientific Advisor for Enlaza Therapeutics.

## ACKNOWLEDGMENTS

The authors thank Katie Hatstat and Solmon McShea for thoughtful feedback on the manuscript and members of the Grabe and DeGrado labs for discussions throughout the project. We are grateful to the National Institutes of Health (R35GM122603 to W.F.D., R01GM118384 to L.W., and R01GM137109 to M.G.) for financial support. M.H. was supported by a Ruth L. Kirschstein NRSA Postdoctoral Fellowship from the National Institute of General Medical Sciences of the National Institutes of Health under award number F32GM163375. L.S. was supported by a Career Transition Award from the National Institute of General Medical Sciences of the National Institutes of Health under award number K99GM157551. S.I. was supported by the Metcalf Program from the University of Chicago. Y.Z. was supported by the National Institutes of Health funded LAUNCH fellowship (5TL1DK139565). The content is solely the responsibility of the authors and does not necessarily represent the official views of the National Institutes of Health. LLMs were used to assist with coding the described workflow, but they have not been used in the writing the text of this manuscript.

