## Supplementary Information for "Zero-shot *de novo* design of covalent protein binders"

**Affiliations:**

### 1. General Information

**Reagents.** Recombinant extra-cellular domain (ECD) of HER2 receptor (cat. no. HE2-H5253-100ug) was purchased from ACROBiosystems. DNA was purchased from IDT. His-Pur Ni-NTA Resin (cat. no. 88221) was purchased from Thermo Scientific. Dulbecco's Modified Eagle Medium (DMEM, cat. no. 11965092) and RPMI 1640 medium (cat. no. 11875093) were purchased from Fisher Scientific. The nuclear stain 4′,6-diamidino-2-phenylindole (DAPI) was purchased from Cell Signaling Technologies. Cy3-NHS was purchased from Lumiprobe (cat. no. 11020, CAS 2632339-91-2). Laemmli sample buffer was purchased from Bio Rad (cat. no. 161-0747). Fetal bovine serum (FBS) was purchased from GIBCO (cat. no. 10099141). The ClonExpress® Ultra One Step Cloning Kit (cat. no. C115-02) from Vazyme was used. Ultrafiltration centrifugation tubes with a molecular weight cutoff of 10 kDa were purchased from Millipore (cat. no. UFC501024).

**Antibodies.** Anti-his$_6$ (cat. no. 66005) and anti-GAPDH (cat. no. 60004) antibodies were purchased from Proteintech. Anti-HER2 antibody (Cat. No. 2165S) was purchased from Cell signaling. Secondary anti-rabbit antibody (cat. no. sc-2357) was purchased from scbiotech.

**Cell Lines.** SKOV3 and MDA-MB-231 cells were cultured in DMEM with 10% fetal bovine serum and 1% penicillin-streptomycin. NCI-N87 cells were cultured in RPMI 1640 with 10% fetal bovine serum 1% penicillin-streptomycin. Cells were incubated at 37 ℃ in 5% $CO_2$ and passaged 2-3 times a week.

### 2. Computational Design Methods

#### Bindcraft

Crosslink-unaware scaffold generation was conducted using BindCraft (https://github.com/martinpacesa/BindCraft), as implemented in CoLab. The default four stage design protocol was used (design with logits, then softmax with logits, then one-hot encoding, and semi-greedy position scoring matrix used).

A truncated HER2 sequence was used as a target:

QVCTGTDMKLRLPASPETHLDMLRHLYQGCQVVQGNLELTYLPTNASLSFLQDIQEVQG
YVLIAHNQVRQVPLQRLRIVRGTQLFEDNYALAVLDNGDPLNNTTPVTGASPGGLRELQ
LRSLTEILKGGVLIQRNPQLCYQDTILWKDIFHKNNQLALTLIDTNRSRACHPC.

All computational design work reported in this paper used that truncated sequence.

Residues 88,89, 133, and 156 were indicated as hotspots, and a total length of 80-100 was targeted for the binder. Hallucinated backbones were filtered using default parameters. Specifically, these include average pLDDT (0.8), average pTM (0.55), average ipTM (0.35), average binder energy score (0), average i_pAE (0.35), average surface hydrophobicity (0.35), average shape complementarity (0.6), average dG (0), average dSASA (1), average number of interface residues (7), average number interfaceHbonds (3), average number of interface unsaturated H-bonds (4), average binder loop (90%), average interface AAs.K: (3), average interface AAs.M: (3), average hotspot RMSD (6), average binder pLDDT (0.8), and average binder RMSD (3.5).

We selected the top candidate by i_pAE (predicted interface alignment score) to advance to iterative optimization. Eighteen trajectories survived the initial optimization stage, and six

trajectories based on four scaffolds advanced through all filters. The top design, selected by average predicted log likelihood (0.95) was carried forward to optimization. Its initial sequence was:
PPIIFKAKGSWEVMPLFFQFIEDIYFEKDNVLKDPRFSEEEKELVKEAKEKMKGKSEEEK
RKIIIEAVKKYAEKHNIELTIE

#### Rotamer Generation

Conformers structures were searched and optimized using the conformer–rotamer sampling tool (CREST) with an iterative metadynamics and genetic crossing (IMD-GC) workflow,[1] as implemented on the Rowan platform.[2] Bis-*p*-ethyl-phenyl-sulfonic diester structures were sampled by IMD-GC with the GFN-FF force field,[3] and the lowest energy conformers were reoptimized with the AIMNET2(ωB97M-D3) neural network potential.[4] The lowest energy conformers were selected for further optimization (Figure S1).

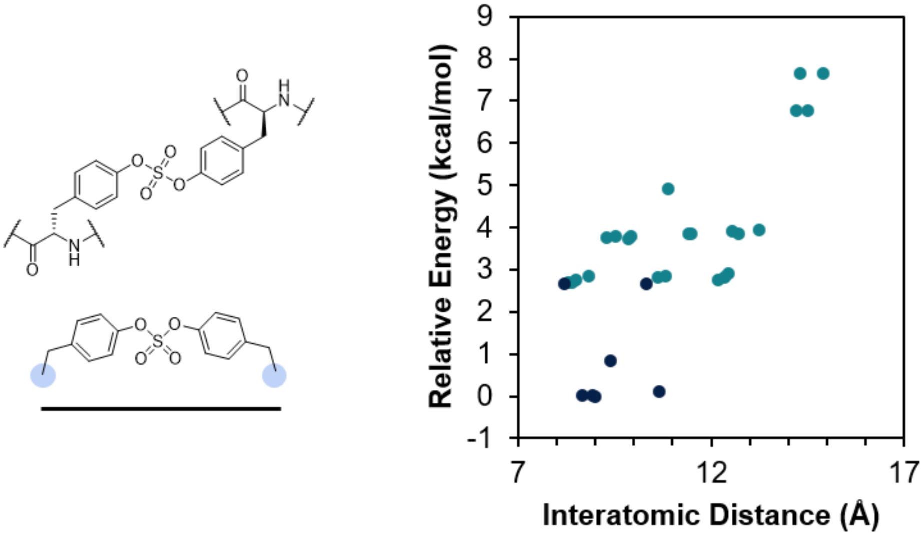

**Figure S1.** A comparison of conformer energy and end-to-end distance. The product of SuFEx crosslinking (top left) was modeled as bis(4-ethylphenyl)-sulfate. The lowest energy subset of conformers (navy) was subjected to further geometry optimization.

#### Geometry optimization calculations

Density functional theory (DFT) calculations were performed in ORCA 6.1.1[5,6] to further optimize the geometries of the products of the SuFEx covalent reaction. A dispersion corrected[7,8] B3LYP- D3BJ functional[9] was used with the def2-TSVP basis set[10] and SMD solvation model[11]. Chlorobenzene parameters were used to mimic the dielectric within a protein-protein interface. The optimized structure was determined to be a local minimum by analysis of vibrational frequency calculations, which show no imaginary frequencies, and the optimized coordinates are reported (Section S5).

#### RFDiffusion3

The construct containing HER2 and the product model was used as an input for RFdiffusion3. Specifically, product geometries from DFT optimization were superimposed on the target nucleophile in the truncated HER2 model. The conformer that projected the alpha carbon on the

incoming Uaa the greatest distance was selected. The S, O1, and O2 atoms from sulfate (CCD entry SO4) were superimposed on the corresponding atoms in the product. An L-tyrosine residue was superimposed on the corresponding atoms contributed by FSY to the product. These three molecular entities were then provided as context for scaffold generation with RFdiffusion3. Hotspots were used to steer unindexed generation of an 80-100 residue backbone, specified as:
"select_hotspots": { "A89": "OH,CZ", "A88": "ND2,OD1", "A156": "CD1,CD2", "A133": "OE1,NE2"}. Fifty-three batches of size ten were run.

#### Designability analysis

For each designed scaffold, sequence design was carried out with SolubleMPNN. Five sequences were designed per backbone, with temperature 0.2, batch size 1, number of batches 5, amino acids C and H omitted, and a bias of F:1.0, M:-3.0, and A:-0.8. A python script was used to identify the residue corresponding to FSY and to hold it fixed; all other residues in the binder chain were allowed to vary. Boltz2 was used for structure prediction. Each design was predicted with recycling steps: 5, but all other parameters were default. A multiple sequence alignment was supplied for the truncated HER2 domain, and binders were predicted in single sequence mode.

#### Optimization workflow

We used the TERN workflow to optimize protein designs. This workflow has been released on Github at https://github.com/degrado-lab/tern.

TERN was run on a cloud A10 GPU accessed through the Lambda platform. In each iteration, conserved residues (the site designed for FSY incorporation) were locked, and LASErMPNN was used for sequence design. Boltz2 was then used for structure prediction.

This workflow is also compatible with ESMFold2 for structure prediction, and the workflow has been designed to operate with SLURM jobs schedulers in addition to on a single instance with a GPU.

In the TERN workflow, parameters like chains to predict, ligands, variable and fixed sites, and other sequence design and structure prediction parameters are specified in a single optimization configuration file. The python orchestrates than generates and submits LASErMPNN jobs, followed by structure predictor jobs. Structures can be aligned as specified in the configuration file, and filtered based on these alignments. For example, one might chose to align on a protein’s Cα atoms, and measure on a ligand’s RMSD relative to an input template. One can also specify per-variant metrics for filtering and optimization. For example, filters could be applied to a structure predicted with a bound ligand to have a global pLDDT of 0.9 and by structures of the same protein, predicted without a ligand, to have a protein backbone pLDDT of 0.8. Derived metrics can also be specified in the config file and used for filtering or selection.

### Design funnel

**Table S1.** Binder-first branch design funnel.

| Step | Tools | Number |
| --- | --- | --- |
| Scaffold generation | BindCraft (AF2 and ProteinMPNN) | 6 sequences (4 scaffolds) |
| Scaffold selection | Filtering step | 1 |
| Optimization workflow | TERN workflow on LASErMPNN and Boltz2 | 3 parallel campaigns of (10 sequences) x (10 generations) |
| Sequence selection | Filtering step: top ipTM | 4 designs |

**Table S2.** Chemistry-first branch design funnel.

| Step | Tools | Number |
| --- | --- | --- |
| Conformer generation | CREST | 20 |
| DFT Optimization | ORCA | 7 |
| Conformer selection | Filtering step | 1 |
| Scaffold generation | RFDiffusion3 | 530 scaffolds |
| Designability workflow | SolubleMPNN & Boltz2 | 530 scaffolds x 5 sequences |
| Scaffold selection | Filtering step | 2 |
| Optimization workflow | TERN workflow on LASErMPNN and Boltz2 | 2 scaffolds x (30 sequences) x (10 generations) |
| Sequence selection | Filtering step: top average ipTM | 7 designs |

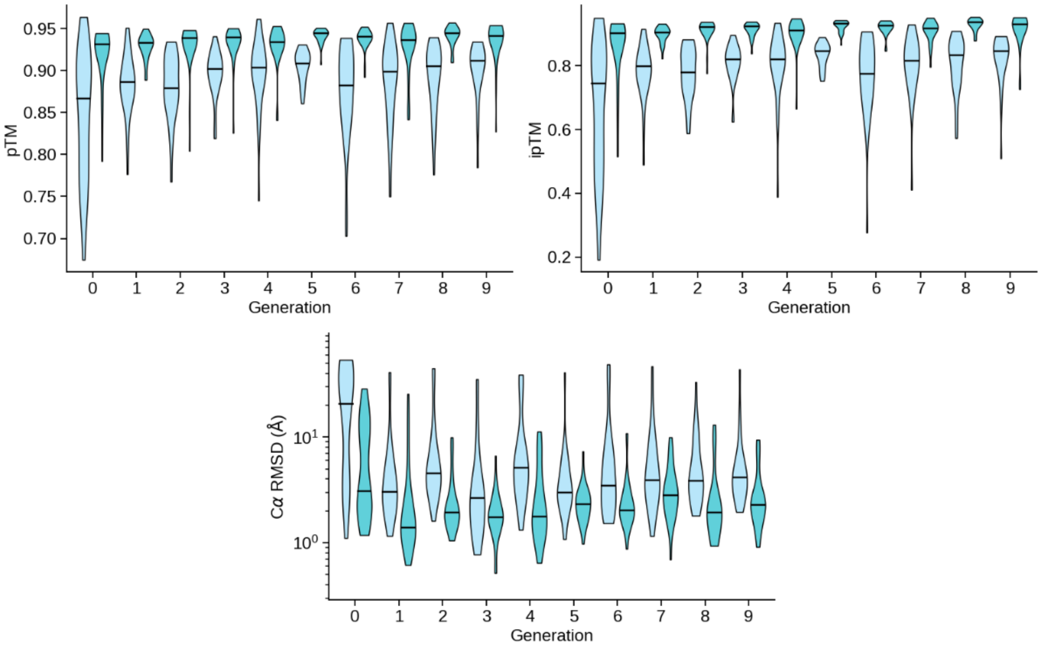

**Figure S2.** Boltz2 predicted pTM, ipTM, and Cα RMSD with (teal) and without (sky blue) covalent constraints across cycles of iterative design for NovoCov-8-12. For Cα RMSD, the HER2 chain of each predicted structure was aligned on its design model, and the RMSD of the binder chain was calculated.

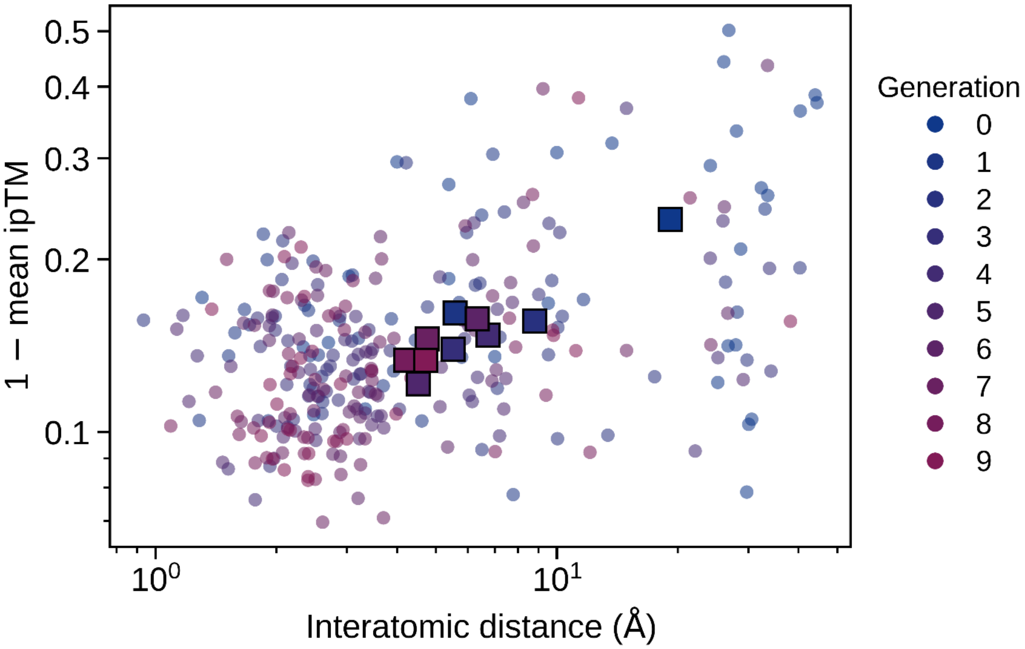

**Figure S3.** A log-log plot of the iterative optimization process. Over successive generations, the average distance between the tyrosine hydroxyl oxygen atoms during unconstrained structure prediction decreases (moves to the left) and the mean ipTM score (averaged over free and constrained structure predictions) increases. The ipTM score is plotted as 1- ipTM so that high ipTM values can be better represented on a log scale without overplotting.

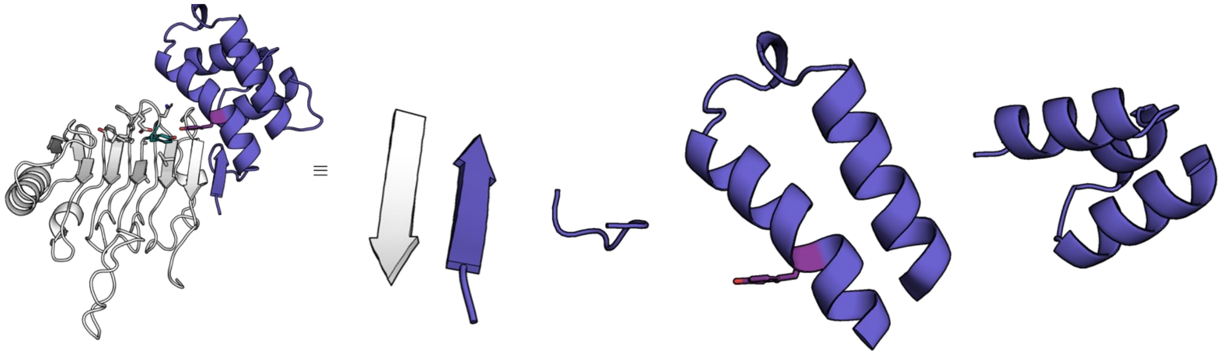

**Figure S4.** Retro-structural analysis of NovoCov-8. The proein begins with an N-terminal beta-sheet (residues 1-6) that caps the terminal beta sheet (residues 180-186) of HER2 (Fig. S4). Next, a turn partially caps this first beta sheet, increasing its stability. A helix-loop-helix (HLH) motif follows, with a left-handed crossing that positions the principal axes of the two helices to be close to parallel. Pro22 disrupts the first helix, allowing it to bend back towards HER2’s 109-111 loop and pack against it. The protein concludes with a short three-helix bundle that packs orthogonally to the first HLH, buttressing it, contacting the 176-178 loop of HER2, and bringing the terminal Arg92 into proximity to cap first helix of the NovoCov-8.

### 3. *In vitro* Experiments

**Cloning of Proteins.** All synthetic DNA fragments encoding proteins were cloned into the pBAD vector with a C-terminal 6×His tag. Briefly, codon-optimized gene fragments were ligated into NdeI- and HindIII-digested pBAD vectors using the ClonExpress® Ultra One Step Cloning. To introduce TAG codons at specific positions, site-directed mutagenesis was performed. Amino acid sequences of all proteins used in this study are listed in Table S3. DNA sequences are also included in the table, and segments originating from the vector are highlighted in orange.

**Table S3**. Protein and DNA sequences for the designed constructs.

| Name | FSY Position | Protein sequence | DNA sequence |
| --- | --- | --- | --- |
| Y-NovoCov-1 | 26 | MPLVVKAK<br>GPVDTVPRF<br>FTFVSDIFXD<br>TDRVLTDPR<br>FTEAEKKAV<br>VDAQEAMK<br>GKTKQEQH<br>AIIKEAAENF<br>AKANNIEINI<br>TGGGGSHHH<br>HHH | taagaaggagatataCATATGCCGCTGGTGGTGAAA<br>GCCAAAGGCCCGGTGGATACCGTGCCGCGT<br>TTTTTCACCTTCGTGTCAGATATTTTTTAGGA<br>TACCGATCGCGTGCTGACCGATCCGCGCTTT<br>ACCGAAGCCGAAAAAAAAGCGGTGGTGGAT<br>GCGCAGGAAGCGATGAAAGGCAAAACCAA<br>ACAGGAACAGCATGCGATTATTAAAGAAGC<br>GGCGGAAAATTTTGCGAAAGCGAACAATAT<br>TGAAATTAACATTACCGGCGGCGGTGGAAG<br>CCATCACCATCACCATCATTAAAAGCTTGGC<br>TGTTTTGGCGGA |
| Y-NovoCov-2 | 22 | KAIVVVVSG<br>PADKVPLAF<br>NVVXSIVLL<br>KDGYKTDER<br>FTQEEKELV<br>AEAQAKVK<br>NASEDEKFA<br>ILKEAIEKYE<br>AKHDVTIKL<br>KGGGGSHH<br>HHHH | taagaaggagatataCATATGAAAGCCATTGTGGTG<br>GTGGTGAGCGGCCCGGCAGATAAAGTGCCG<br>CTGGCGTTTAACGTGGTGTAGAGCATTGTGC<br>TGCTGAAAGATGGTTATAAAACCGATGAAC<br>GCTTCACCCAGGAAGAAAAAGAACTGGTGG<br>CGGAAGCGCAGGCGAAAGTGAAAAATGCGA<br>GCGAAGATGAAAAATTTGCCATTCTGAAAG<br>AAGCGATTGAAAAATACGAAGCGAAACACG<br>ATGTGACCATTAAACTGAAAGGCGGCGGTG<br>GAAGCCATCACCATCACCATCATTAAAAGCT<br>TGGCTGTTTTGGCGGA |
| Y-NovoCov-3 | 22 | MPVVVVVS<br>GPADEVPLA<br>FDVIXSIWLD<br>TDRWKTDPR<br>FTQEERDLV | taagaaggagatataCATATGCCGGTAGTGGTGGTG<br>GTGAGCGGCCCGGCGGATGAAGTGCCGCTG<br>GCCTTTGATGTGATTTAGAGCATCTGGCTGG<br>ATACCGATCGCTGGAAAACCGATCCGCGCTT<br>TACCCAGGAAGAACGCGATCTGGTGCAGCG |

| | | | |
| --- | --- | --- | --- |
| | | QRAQAELKGASEEQKIAILSKAINEYEARHNVKIELRGGGGSHHHHHH | CGCGCAGGCGGAACTGAAAGGCGCCAGCGAAGAACAGAAAATTGCGATTCTGAGCAAAGCGATTAACGAATATGAAGCGCGCCACAACGTGAAAATCGAACTGCGCGGCGGCGGTGGAAGCCATCACCATCACCATCATTAAAAGCTTGGCTGTTTTGGCGGA |
| Y-NovoCov-4 | 22 | MPLVVKASGPVDELPRFFEFTXDIYFHTDRVLNNPNFSQEEKNLVREAQEAMIGKTDEEKNSIIITAIKKYAAKHNIKLRISHHHHHH | taagaaggagatataCATATGCCGCTGGTGGTGAAAGCCAGCGGCCCGGTGGATGAACTGCCGCGCTTTTTTGAATTTACCTAGGATATTTACTTTCATACCGATCGTGTGCTGAATAATCCGAACTTTAGCCAGGAAGAAAAAAACCTGGTGCGTGAAGCGCAGGAAGCGATGATTGGCAAAACCGATGAAGAAAAAAATAGCATTATTATCACCGCCATTAAAAAATATGCGGCGAAACATAATATTAAACTGCGTATTAGCGGCGGCGGTGGAAGCCATCACCATCACCATCATTAAAAGCTTGGCTGTTTTGGCGGA |
| Y-NovoCov-5 | 83 | MMPKVGDVWEVVAVEQSSIPEKKITGVEVGDKVKIVAVDEANNRVVIVFDKDFYIGDILVPAGTKVPAKVVTGSEEEVTLELXGGTKIVLRKVHHHHHH | taagaaggagatataCATATGATGCCGAAAGTGGGTGATGTGTGGGAAGTGGTGGCGGTGGAACAGAGCAGCATTCCGGAAAAAAAAATTACCGGCGTGGAAGTGGGCGATAAAGTGAAAATTGTGGCGGTGGATGAAGCGAATAATCGTGTGGTGATTGTGTTCGATAAAGATTTTTATATTGGCGATATTCTGGTGCCGGCCGGCACCAAAGTGCCGGCGAAAGTTGTGACGGGCAGCGAAGAAGAAGTGACCCTGGAACTGTAGGGCGGTACCAAAATTGTGCTGCGTAAAGTGCATCACCATCACCATCATTAAAAGCTTGGCTGTTTTGGCGGA |
| Y-NovoCov-6 | 83 | MMPKVGDVWEVVNVEESSVPEKKVTGVHVGDKVTVVAVNEAEKRVQIVFNKDFFIGDIKVPAGTKVPAKVVSGTSTEVVLELXGGTKITLRKVHHHHHH | taagaaggagatataCATATGATGCCGAAAGTGGGCGATGTCTGGGAAGTGGTGAACGTGGAAGAAAGCAGCGTTCCGGAAAAAAAAGTGACCGGCGTGCATGTGGGTGATAAAGTGACCGTGGTGGCGGTGAATGAAGCCGAAAAACGTGTGCAGATTGTGTTTAACAAAGATTTCTTTATTGGCGATATTAAAGTGCCGGCGGGCACCAAAGTGCCGGCGAAAGTGGTGAGCGGTACCAGCACCGAAGTGGTGCTGGAACTGTAGGGCGGCACCAAAATTACCCTGCGCAAAGTGCATCACCATCACCATCATTAAAAGCTTGGCTGTTTTGGCGGA |
| Y-NovoCov-7 | 83 | SMPEVGDVWEVVDVVQSNVPEKRITGVEKGDHVTIVAVNKEENR | taagaaggagatataCATATGAGCATGCCGGAAGTGGGCGATGTGTGGGAAGTGGTGGATGTGGTGCAGAGCAACGTGCCGGAAAAACGTATTACCGGCGTGGAAAAAGGCGATCATGTGACCATTGTGGCGGTTAACAAAGAAGAAAATCGCGTG |

| | | | |
|---|---|---|---|
| | | VSIVFDKDF<br>YIGDVLVPA<br>GTKVPAKVV<br>TGTDDKVTL<br>ELXGGTKIIL<br>EKVHHHHH<br>H | AGCATTGTGTTTGATAAAGATTTTTATATTG<br>GCGATGTGCTGGTGCCGGCGGGCACCAAAG<br>TGCCGGCCAAAGTGGTGACCGGCACCGATG<br>ATAAAGTGACCCTGGAACTGTAGGGTGGCA<br>CCAAAATTATTCTGGAAAAAGTGCATCACC<br>ATCACCATCATTAAAAGCTTGGCTGTTTTGG<br>CGGA |
| Y-NovoCov-8 | 20 | MYKAYIHGE<br>QVNPDAFRQ<br>LXQPLTATL<br>AAVKDPAD<br>VTDAQGEA<br>VAAGLQALF<br>PGLTVEAAA<br>QTFGRALGL<br>SEEAVAAIRS<br>AKDLLQALI<br>AARGGGGS<br>HHHHHH | taagaaggagatataCATATGTACAAGGCGTATATT<br>CATGGTGAACAGGTGAACCCGGATGCATTT<br>CGTCAGCTGTAGCAGCCGCTGACCGCCACCC<br>TGGCAGCCGTGAAAGATCCGGCGGATGTGA<br>CCGATGCCCAAGGCGAAGCGGTGGCGGCGG<br>GCCTGCAGGCGCTGTTTCCGGGTTTAACCGT<br>CGAAGCGGCGGCACAAACCTTTGGCCGTGC<br>ACTGGGCCTGAGCGAAGAAGCGGTTGCGGC<br>GATTCGCTCAGCCAAAGATTTATTACAGGCC<br>CTGATTGCGGCCCGTGGCGGCGGTGGAAGC<br>CATCACCATCACCATCATTAAAAGCTTGGCT<br>GTTTTGGCGGA |
| Y-NovoCov-9 | 20 | SYKAYISGV<br>QVNPEAFRK<br>LXTPLTDTL<br>AAVKNPAD<br>VTDAQAQA<br>VAEGLRALY<br>PELSEVEAA<br>RTFGRALGL<br>SEEAVAAIK<br>SAGDFLQAM<br>IASRGGGGS<br>HHHHHH | taagaaggagatataCATATGAGCTATAAAGCATAT<br>ATTAGCGGCGTTCAGGTGAATCCGGAAGCG<br>TTTCGTAAACTGTAGACCCCGCTGACCGATA<br>CCCTGGCGGCCGTGAAAAATCCGGCGGATG<br>TAACCGATGCGCAGGCGCAGGCCGTGGCGG<br>AAGGCCTGCGCGCCCTGTATCCGGAACTGTC<br>AGAAGTGGAAGCGGCGCGTACCTTTGGCCG<br>CGCGCTGGGCCTGAGCGAAGAAGCGGTGGC<br>GGCGATTAAATCAGCAGGCGATTTCCTGCA<br>GGCGATGATTGCGTCGCGTGGCGGCGGTGG<br>AAGCCATCACCATCACCATCATTAAAAGCTT<br>GGCTGTTTTGGCGGA |
| Y-NovoCov-<br>10 | 20 | SFKAYVSGV<br>EVDPEAFKK<br>LXSPLTNTL<br>AAVKNPEDV<br>TEAQGEAVA<br>KGLKALYPE<br>LSEKEAARK<br>FGKQLGLSD<br>AAVAAIESA<br>KDLLRALIA<br>NRGGGGSH<br>HHHHH | taagaaggagatataCATATGAGCTTTAAAGCGTAT<br>GTTAGCGGCGTGGAAGTGGATCCGGAAGCG<br>TTTAAAAAACTGTAGAGCCCGCTGACCAAC<br>ACCCTGGCGGCGGTGAAAAACCCGGAAGAT<br>GTGACCGAAGCGCAGGGCGAAGCGGTAGCC<br>AAAGGCCTGAAAGCCCTGTACCCGGAACTG<br>AGCGAAAAAGAAGCGGCCCGTAAATTTGGC<br>AAACAGCTGGGCCTGAGCGATGCGGCCGTG<br>GCGGCCATTGAAAGCGCGAAAGATCTGCTG<br>CGCGCCCTGATTGCGAATCGCGGCGGCGGT<br>GGAAGCCATCACCATCACCATCATTAAAAG<br>CTTGGCTGTTTTGGCGGA |

| | | | |
|---|---|---|---|
| Y-NovoCov-11 | 20 | GFKAYIAGE<br>EVDPDAFQK<br>LXTPLTDTL<br>AATKDPAKV<br>TTAQGQAV<br>AKGLQALYP<br>DLSVQEAAK<br>TFGRALGLS<br>DEEVAAIKS<br>AKDLLKALI<br>SARGGGGSH<br>HHHHH | taagaaggagatataCATATGGGCTTTAAAGCCTAT<br>ATTGCGGGCGAAGAAGTTGATCCGGATGCC<br>TTTCAGAAACTGTAGACCCCGCTGACCGATA<br>CCCTGGCGGCCACCAAAGATCCGGCGAAAG<br>TTACCACCGCCCAGGGCCAGGCGGTAGCGA<br>AAGGCCTGCAGGCGCTGTACCCGGATCTGA<br>GCGTGCAGGAAGCGGCGAAAACCTTTGGCC<br>GTGCGCTGGGCCTGAGCGATGAAGAAGTGG<br>CGGCGATTAAAAGCGCGAAAGATCTGCTGA<br>AAGCCCTGATTAGCGCGCGTGGCGGCGGTG<br>GAAGCCATCACCATCACCATCATTAAAAGCT<br>TGGCTGTTTTGGCGGA |
| Y-NovoCov-12 | 20 | SFKAYIHGE<br>EVDPQAFQQ<br>LXQPLTQTL<br>SAVKDPADV<br>TEAQGQAV<br>AAGLQALYP<br>QLSIEAAAK<br>TFGKALGLS<br>DDAVAAIKS<br>AQDLLRALI<br>AERGGGGSH<br>HHHHH | taagaaggagatataCATATGTCTTTTAAAGCGTATA<br>TTCATGGCGAAGAAGTGGATCCGCAGGCGT<br>TCCAGCAGCTGTAGCAGCCGCTGACCCAGA<br>CCCTGAGCGCGGTGAAAGATCCGGCGGATG<br>TTACCGAAGCGCAGGGCCAGGCCGTGGCGG<br>CCGGCCTGCAGGCGCTGTATCCGCAGCTGA<br>GCATTGAAGCGGCGGCGAAAACCTTTGGTA<br>AAGCCCTGGGTCTGAGCGATGATGCCGTTGC<br>CGCGATTAAATCAGCGCAGGATCTGCTGCGT<br>GCGCTGATTGCGGAACGTGGCGGCGGTGGA<br>AGCCATCACCATCACCATCATTAAAAGCTTG<br>GCTGTTTTGGCGGA |

**Protein expression.** Plasmids with TAG mutation were co-transformed with pEvol-FSYRS (encoding the FSY-specific synthetase and $tRNA^{Pyl}$ for expression in *E. coli* cells) into DH10B *E. coli* chemical competent cells. The transformants were plated on an LB-Amp100Cm34 agar plate and incubated overnight at 37 °C. A single colony was inoculated into 5 ml of 2×YT-Amp100Cm34 and cultured overnight at 37 °C. The following day, 4 ml of the overnight cell culture was diluted into 200 ml of 2×YT-Amp100Cm34 and agitated vigorously at 37 °C. When OD600 reached 0.8-1.0, the cell culture was induced with 0.2% arabinose and 1 mM FSY (FSY was chemically synthesized as previously reported[12]) and then shaken at 25 °C for 24 h. Cell pellets were collected by centrifugation at 8000 g for 10 min at 4 °C and stored at -80 °C.

To express the Y-NovoCov proteins, DH10B *E. coli* chemical competent cells were transformed with plasmid pBAD-NovoCov-WT. The transformants were plated on an LB-Amp100 agar plate and incubated overnight at 37 °C. A single colony was picked and grown overnight in 5 mL 2xYT supplemented with Amp100 at 37 °C. The following day, 4 ml of the overnight cell culture was diluted into 200 ml of 2×YT-Amp100 and agitated vigorously at 37 °C. When OD600 reached 0.8-1.0, the cell culture was induced with 0.2% arabinose and then shaken at 25 °C for 24 h. Cell pellets were collected by centrifugation at 8000 g for 10 min at 4 °C and stored at -80 °C.

**His-tag protein purification.** The cell pellets were harvested and resuspended in 50 mL lysis buffer (pH 7.4, 1×PBS, 500 mM NaCl, 20 mM imidazole, DNase 0.1 mg/mL and protease inhibitors) and lysed by ultrasonication. The soluble fractions were collected and incubated with His-Pur Ni-NTA Resin at 4 °C for 2 h with constant mechanical rotation. The slurry was loaded into column and washed with 40 mL wash buffer (pH 7.4, 1×PBS, 500 mM NaCl and 20 mM imidazole), and them eluted with 400 µL elution buffer (1×PBS, 250 mM imidazole) for 4 times. The eluents were concentrated by centrifugation with a 10 kDa filter, exchanged into 200 µL of PBS buffer, and stored at -80 °C. Purified proteins were filtered through a 0.22 µm filter prior to use in cell experiments.

**Intact LC-MS.** Electrospray ionization mass spectrometric analysis of intact protein was performed as previously described.[1] Specifically, a Waters ACQUITY UPLC Protein BEH C4 reverse-phase column (300 Å, 1.7 µm, 2.1 mm x 50 mm) was coupled to the Xevo G2-S QTOF. An acetonitrile gradient from 0-95% with 0.1% formic acid was run over 5 min in constant flow rate of 0.5 mL/min at RT. Spectra were acquired from m/z 350 to 2000, at a rate of 1 sec/scan, and then deconvoluted using maximum entropy in MassLynx.

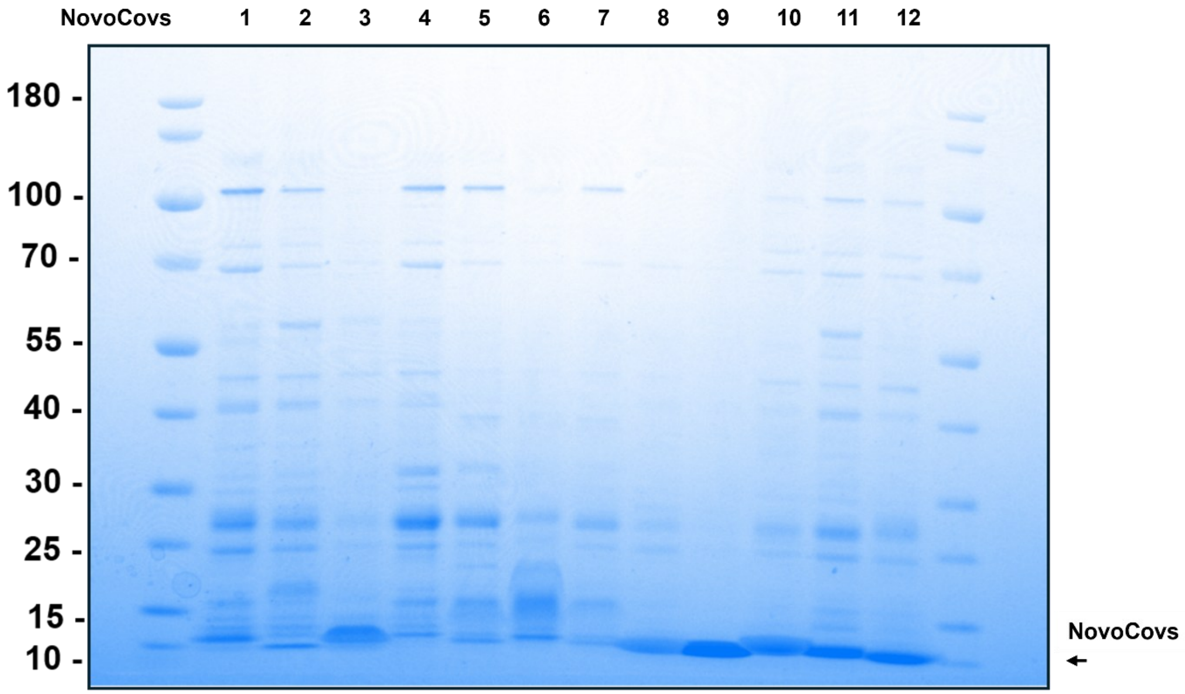

**Figure S5**. A Coomassie-stained SDS gel showing expression levels of NovoCov-1-12 after Ni-IMAC purification of clarified lysate.

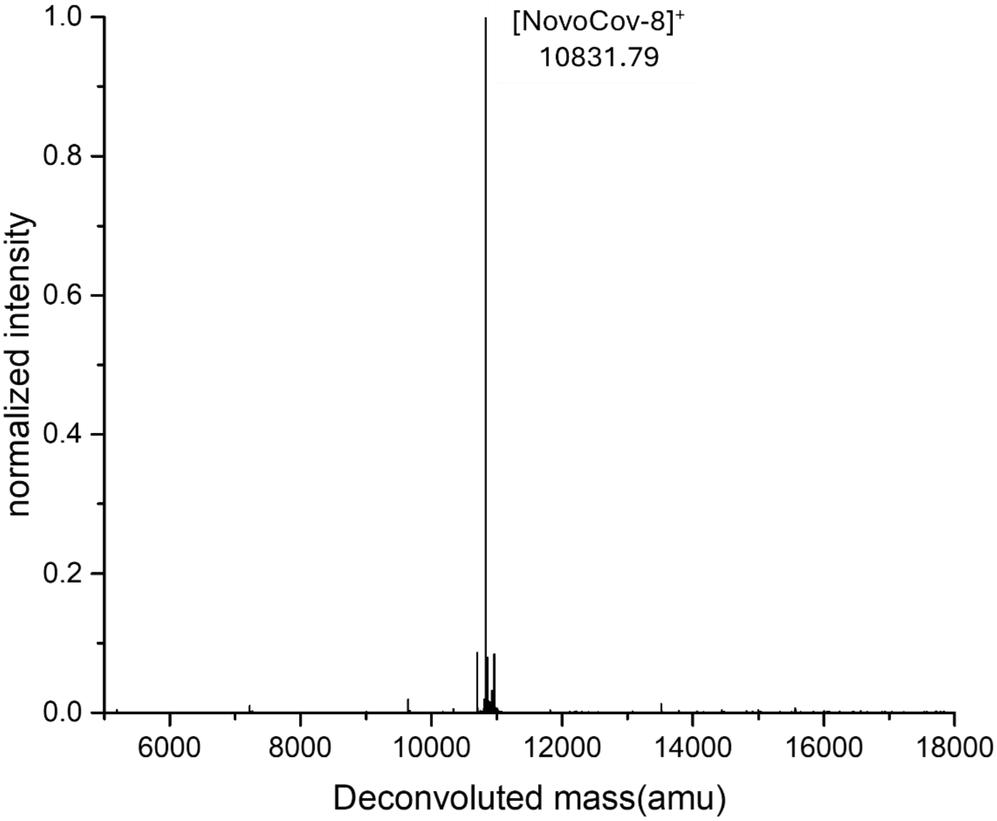

**Figure S6**. The deconvoluted mass spectrum following intact protein LC-MS, showing that the mass of the purified NovoCov-8 matches the expected molecular weight for the binder with FSY incorporation.

**Crosslinking of NovoCovs with HER2 ECD in vitro.** Purified 1 µM NovoCov-FSY was incubated with 1 µM HER2 in 10 uL 1× PBS, pH 7.4 for 16 h or indicated time points at 37 °C. After incubation, 4×Laemmli sample buffer with 2-mercaptoethanol was added into the incubation and heated at 95 °C for 10 min. The samples were separated on SDS-PAGE and analyzed by Western blot. For Western blotting, the PVDF membrane was blocked with 5% milk for 1 h at RT while rocking. The membrane was then treated with 1:10000 anti-his monoclonal antibody in 5% milk at RT with rocking. The membrane was then washed three times with PBST before imaging.

**Crosslinking of NovoCov-8 with HER2 on cells.** SKOV3 cells ($2×10^5$) were seeded in 12-well plates and cultured with complete medium + 10% FBS. After 16 h, 1, 2, or 3 µM NovoCov-8 or 3 µM Y-NovoCov-8 was added into culture for a final 0.5 mL volume. Concurrently, the autophagy inhibitor Bafilomycin A (500 nM) and proteosome inhibitor MG132(10 uM) were added to suppress the degradation of HER2 protein. After 3 h incubation, the cells were washed twice with 1× PBS and dissociated with enzyme free dissociation buffer. The cells were collected and lysed with 100 μL Pierce RIPA buffer with protease inhibitor cocktail for 15 min on ice. The cell lysates were analyzed with Western blots using antibodies specific for His×6 (1:10,000 dilution), HER2 (1:1000 dilution), or GAPDH (1:10000 dilution). The Western blots detecting HER2 required a secondary anti-Rabbit incubation (1:5000 dilution) and were performed as described above.

**Cy3 label of NovoCov-8 proteins.** To fluorescently label the NovoCov proteins, NovoCov-8 or Y-NovoCov-8 protein was added into 500μL of a mixture buffer (200 mM sodium bicarbonate, pH 9.0) at final concentration of 70 μM. The lysine-reactive Cy3-NHS was dissolved in DMF (~10 mg/mL), and 5 μL of this dye was slowly added to the protein solution at room temperature. After incubating at room temperature in dark with gentle shaking for 2 h, the reaction mixture was desalted twice using the PD-10 column (GE) to remove unreacted Cy3 dye, and the Cy3-labelled NovoCov-8 was eluted with PBS buffer and stored at -80 °C.

**Cell surface labeling and imaging.** The Cy3-labeled WT and FSY-containing NovoCov-8 or Y-NovoCov-8 were separately added to SKOV3 (~70% confluent) at the concentration of 3 μM. Cells were cultured at 37 °C with 5% $CO_2$ in the dark for 3 h, after which the cells were washed using gentle conditions (1xPBS buffer, pH 7.4, room temperature, 1 min, three times). After three washes with PBS, the samples were stained DAPI. Samples were imaged using a Nikon Ti Microscope with a Yokogawa CSU-22 spinning disk confocal and a 20× objective lens.

**Flow cytometry.** Cells were collected by centrifugation at 300g for 5 min. Pellets were washed three times with cold PBS. After washing, cells were resuspended in cold PBS for flow analysis. Flow cytometry was performed using a CytoFLEX cytometer (BD LSRFortessa). Data were analyzed with FlowJo (v.10.8.0).

**Enzyme-linked immunosorbent assay.** Human HER2 ECD protein (0.5 µg/mL, 100 µL per well) was added to a 96-well ELISA plate and incubated overnight at 4 °C. The wells were then washed with 1× PBS containing 0.1% TWEEN (PBST) and blocked with 10% milk at 37 °C for 2 h. Following the blocking step, the wells were again washed with PBST. Y-NovoCov-3,8-12 were added and incubated at 37 °C for 2 h. After this incubation, the wells were washed with PBST and incubated with 1:2500 dilution of anti-His monoclonal antibody at 37 °C for 1 h. The wells were then washed with PBST and developed with tetramethylbenzidine for 5 min at RT. To stop the reaction, 2.0 N HCl was added, and the absorbance was measured at 450 nm.

**Fitting of in vitro NovoCov-8 crosslinking data.** Based on the complexation required between the NovoCovs and HER2-ECD prior to crosslinking, we fit the data with a first order model. Given a total concentration of 1 µM NovoCov-8 and 1 µM HER2-ECD and based on the calculated Kd between Y-NovoCov-8 and the HER2-ECD, we calculate that at equilibrium during in vitro assay conditions, 0.523 µM of NovoCov-8 HER2-ECD complex forms. Fitting k in

$$Crosslinked\ Product = F_{HER2 \cdot NovoCov-8}(1 - e^{-kt})$$

gives k = 0.119 ± 0.009 $hr^{-1}$.

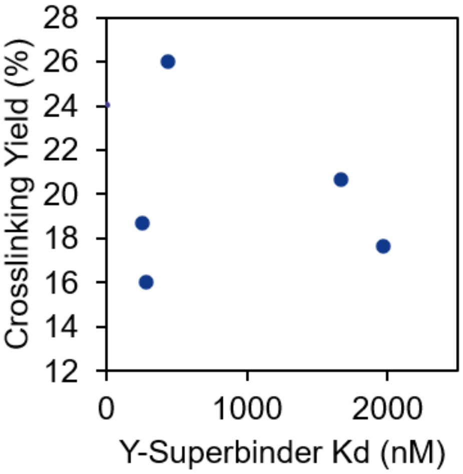

**Figure S7.** Comparison of experimentally determined binding affinities for Y-NovoCov-8 through Y-NovoCov-12 to the crosslinking product yield for NovoCov-8 through NovoCov-12.

### 4. Molecular Dynamics Simulations

#### FSY parameterization and Structure Preparation (NovoCov-8 through NovoCov-12)

The initial chemical structure for the noncanonical amino acid FSY was generated using the chemical drawing tool in CHARMM-GUI Ligand Reader,[13] with an N-terminal acetyl cap and a C-terminal N-methylamide cap to approximate the chemical environment of an internal amino acid. The resulting MOL2 file was manually inspected and corrected for aromatic carbon and oxygen atom types (O.2, sp2 oxygen, was assigned to the linker oxygen of Ar-O-S and was changed to O.3, sp3 oxygen; carbons on the aromatic ring were changed from C.3 to C.ar).

The capped FSY structure was geometry-optimized using Gaussian09[14] at the Hartree–Fock (HF)/6-31G(d) level of theory with tight self-consistent field (SCF) convergence criteria. The molecular electrostatic potential (ESP) was subsequently calculated at the same level of theory using the Merz–Kollman scheme[15,16]. The ESP data were extracted using espgen[17], and atomic partial charges were derived through a two-stage restrained electrostatic potential (RESP) fitting procedure[18]. In the first stage, weak hyperbolic restraints were applied to non-hydrogen atoms, followed by a second stage in which charges on methyl and methylene carbons and their attached hydrogens were refitted under stronger restraints while the remaining charges were held fixed.

The resulting RESP charges were assigned to the capped FSY structure using Antechamber[19]. The ACE and NME capping groups were subsequently removed using prepgen. Missing bonded and nonbonded force-field parameters were identified and assigned using parmchk2[17] with GAFF2[20], producing the custom FSY residue parameters (FSY.prepi and FSY.frcmod).

For simulation system preparation, Boltz2 models of binder bound to a truncated portion of the HER2 extracellular domain were used as a starting point for all MD simulations. Any existing hydrogen atoms were first removed from the HER2-NovoCov complex before parameterization with AMBER FF19SB[21], GAFF2, and the FSY residue parameters using tleap[17]. The system was solvated with OPC water[22] and neutralized with 0.15 M NaCl.

#### System Preparation and Equilibration

All simulations were performed using Amber22[23,24], and AMBERTools 22[17] was used in analysis. Structures were minimized for 5,000 total cycles. The first 1,000 cycles were conducted using the steepest descent algorithm before switching to conjugate gradient minimization. Positional restraints with a force constant of 5 kcal/mol/$Å^2$ were applied across all protein heavy atoms, excluding water molecules and counterions. Minimized systems were heated from 0 K to 310 K in an NVT ensemble over 100 ps using a Langevin thermostat[25]. Positional restraints were maintained on the protein and sidechains, including hydrogens. For some replicates across NovoCov8-12, harmonic distance restraints (3.0 Å, 2.5 kcal/mol/$Å^2$) were applied to four terminal H-bond pairs (Gln1-Val32, Gln34-Cys3, Gln34-Gly5, and Asn36-Thr6) during heating, equilibration, and production to prevent the truncated HER2 tail from detaching.

Next, a four-step NPT equilibration was carried out at 310 K and 1 bar to stabilize box density and systematically relieve the positional restraints imposed during the NVT step. Positional restraints of 5 kcal/mol/$Å^2$ were applied to protein backbone and sidechain atoms, including hydrogen atoms, for 500 ps, followed by 2 ns with restraints restricted to protein backbone atoms. Next, during a 2 ns step, positional restraints (5 kcal/mol/$Å^2$) were narrowed exclusively to protein backbone heavy atoms. Over 1.23 ns, these restraints were then relaxed to 1 kcal/mol/$Å^2$. Temperature was regulated at 310 K using a Langevin thermostat, and pressure was maintained at 1 bar using a Monte Carlo barostat[26] with an isotropic pressure relaxation time (τp) of 2 ps. Throughout equilibration, all bonds involving hydrogen atoms are constrained with the SHAKE algorithm.[27] A 10 Å non-bonded cutoff was enforced, with Lennard-Jones force-switching[28] between 8 and 10 Å, following our previously reported method.[29]

#### Production

Production trajectories were performed for 1 μs per system without positional restraints in an NPT ensemble at 310 K and 1 bar. Each 1 μs simulation was run as a series of 1,000 successive 1 ns production segments and concatenated. An integrator time step of 4 fs was enabled by Hydrogen Mass Repartitioning (HMR).[30] Temperature and pressure were maintained using a Langevin thermostat and a Monte Carlo barostat (τp = 2.0 ps). Non-bonded cutoff thresholds matched equilibration settings (10 Å cutoff with a force-switch at 8 Å). Coordinates were saved every 200 ps. Replicate simulations were initiated from identical starting structures subjected to independent minimization, heating, and equilibration.

#### Analysis

Both global RMSD (entire binder +HER2 complex) and local RMSD (covalent binder superposed onto HER2) were calculated. The highly flexible loop on HER2 (residues 165-180) was excluded from alignment and RMSD calculations.

A Near-Attack Conformation (NAC) frame was defined as a trajectory snapshot satisfying two geometric criteria: interatomic distance between the nucleophilic Tyrosine oxygen on HER2 and the FSY sulfur on the binder is $< 3.5$ Å, and the angle formed between the nucleophilic oxygen, FSY sulfur, and FSY fluorine is $> 150º$. Python scripts parsed all production trajectories to quantify the total count and proportion of reactive NAC frames per design.

#### Comparison of computational metrics to experimental data

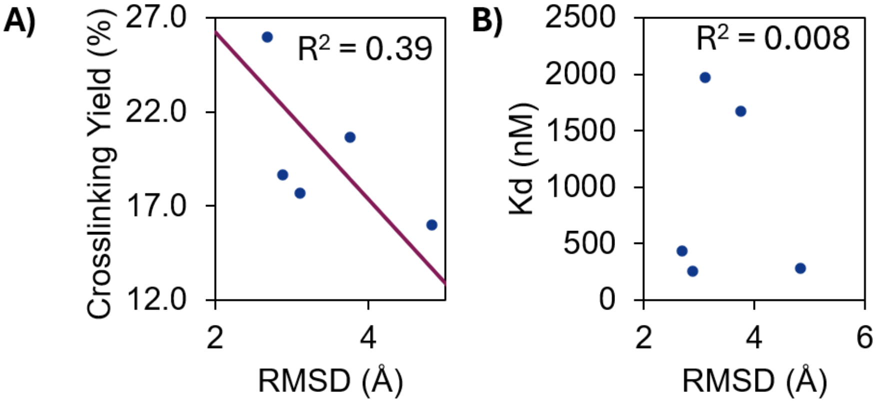

**Figure S8.** Comparison of the NovoCov chain RMSD to the experimental crosslinking yield (A) and experimental binding affinity (B).

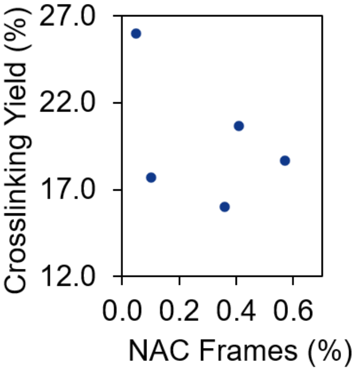

**Figure S9.** Comparison of experimental crosslinking yield and the percentage of NAC-containing frames, defined as those where the interatomic distance between the nucleophilic Tyrosine oxygen on HER2 and the FSY sulfur on the binder is $< 3.5$ Å and the angle formed between the nucleophilic oxygen, FSY sulfur, and FSY fluorine is $> 150º$.

### 5. Cartesian coordinates and energies of DFT-computed structures

#### Bis(4-ethylphenyl)-sulfate conformers (Charge 0, multiplicity 1):

##### Conformer 1

Summary of contributions to the inner energy U:

| | | |
|---|---|---|
| Electronic energy | ... | -1319.51313923 Eh |
| Zero point energy | ... | 0.31170367 Eh |
| Thermal vibrational correction | ... | 0.01716856 Eh |
| Thermal rotational correction | ... | 0.00141627 Eh |
| Thermal translational correction | ... | 0.00141627 Eh |
| Total thermal energy | ... | -1319.18143446 Eh |

Cartesian Coordinates:

| | | | |
|---|---|---|---|
| O | 0.01000838737551 | 1.73987653502600 | 2.30315480877958 |
| S | -0.11162055752206 | 2.73253904315080 | 1.28377923441415 |
| O | -1.59748153747525 | 2.77874533860907 | 0.71279840913869 |
| C | -2.16853187747039 | 1.60206618834703 | 0.17463421736908 |
| C | -2.62378172273992 | 0.60082134023059 | 1.01404042557930 |
| C | -3.18213190493104 | -0.53668498327875 | 0.44386919277353 |
| C | -3.29476916063375 | -0.67416342561474 | -0.94143133687723 |
| C | -3.82839842195237 | -1.94592638215876 | -1.54677150316475 |
| C | -2.72197933807523 | -2.98396716133664 | -1.76742697446819 |
| H | -1.95288475089893 | -2.59705864483405 | -2.43995266231970 |
| H | -2.23953086922142 | -3.24632976803884 | -0.82309915747335 |
| C | -2.84662916233858 | 0.37089067999747 | -1.75179399090135 |
| C | -2.27857082208896 | 1.51342490365898 | -1.20148808217337 |
| O | 0.69086158612586 | 2.26324185096127 | -0.01279489667395 |
| C | 1.45520957636412 | 1.07135804263655 | -0.00332477303588 |
| C | 0.87359336082256 | -0.11289896865701 | -0.41758411485236 |
| C | 1.65944739233051 | -1.25822711702807 | -0.46026251511881 |
| C | 3.00639101539566 | -1.22832525834631 | -0.09345386527356 |
| C | 3.85900960515633 | -2.46727914020456 | -0.18542508456719 |
| C | 4.52346081110435 | -2.61793919224640 | -1.55822517562047 |
| H | 5.13103103187863 | -3.52492758318455 | -1.59727063481252 |
| H | 5.17210232098921 | -1.76582426551613 | -1.77414417060238 |
| C | 3.55462750960647 | -0.01190573520313 | 0.31875150979982 |
| C | 2.78571124691974 | 1.14481558735140 | 0.36673240261090 |
| O | 0.21339536283301 | 4.09482784679622 | 1.53634567150285 |
| H | -2.53281643978260 | 0.70341371815705 | 2.08600100708407 |
| H | -3.53523342839686 | -1.33166298813388 | 1.08946359926378 |
| H | -4.30901555058948 | -1.72137412596022 | -2.50174278752319 |
| H | -4.59361765897833 | -2.36797980916577 | -0.89108125934667 |
| H | -3.12870779164112 | -3.89773660390747 | -2.20641505887716 |
| H | -2.93249684578978 | 0.28780277145978 | -2.82841252501588 |

| | | | |
|---|---|---|---|
| H | -1.91456078394338 | 2.31833732208473 | -1.82542540337749 |
| H | -0.16981003133487 | -0.14249561958352 | -0.69473136849195 |
| H | 1.21250638125785 | -2.19187353823688 | -0.78018330682707 |
| H | 3.77362631215494 | -2.67739549680243 | -2.35044012484320 |
| H | 4.59707443589479 | 0.03320372325265 | 0.60996895009590 |
| H | 3.20838623682634 | 2.08736009260559 | 0.68883080603501 |
| H | 3.24196470097628 | -3.34648599428001 | 0.01451957253409 |
| H | 4.63079464179217 | -2.43352999260706 | 0.58714409525690 |

**Conformer 2**

Summary of contributions to the inner energy U:

| | | |
|---|---|---|
| Electronic energy | ... | -1319.51316115 Eh |
| Zero point energy | ... | 0.31161378 Eh |
| Thermal vibrational correction | ... | 0.01720020 Eh |
| Thermal rotational correction | ... | 0.00141627 Eh |
| Thermal translational correction | ... | 0.00141627 Eh |
| Total thermal energy | | -1319.18151464 Eh |

Cartesian Coordinates:

| | | | |
|---|---|---|---|
| O | -0.15038935293234 | 3.96163309279726 | -2.03600192254238 |
| S | 0.16592370282235 | 2.62846582610758 | -1.65139497102948 |
| O | -0.66618998922099 | 2.28131139283171 | -0.33558397402771 |
| C | -1.43475072219830 | 1.09550414326675 | -0.24902045529984 |
| C | -0.86166579422198 | -0.05229268332489 | 0.26748929746360 |
| C | -1.65479778786984 | -1.18496522332450 | 0.40548763708691 |
| C | -3.00069506287056 | -1.17853167206449 | 0.03333119746609 |
| C | -3.86202397210694 | -2.39849317868967 | 0.23269706284887 |
| C | -4.52382748218344 | -2.42471964173876 | 1.61492390815926 |
| H | -3.77213863533701 | -2.42481424702738 | 2.40763856650195 |
| H | -5.16211081795399 | -1.54988434771178 | 1.75855261239985 |
| C | -3.53980466305187 | 0.00077785716370 | -0.48494301932760 |
| C | -2.76326812395194 | 1.14431080570705 | -0.62994463586339 |
| O | 1.63858460422040 | 2.72693477439746 | -1.05312478460976 |
| C | 2.19206877285048 | 1.60459984054995 | -0.39428768553734 |
| C | 2.66325693780459 | 0.52875352873368 | -1.12557345038868 |
| C | 3.20042597716376 | -0.55305598567308 | -0.43833661899926 |
| C | 3.27702613852944 | -0.56198404605628 | 0.95609001676595 |
| C | 3.78698840335113 | -1.77359930183270 | 1.69138242903789 |
| C | 2.66496472192693 | -2.77311413873225 | 1.99566786696360 |
| H | 1.88950807071865 | -2.31317272436612 | 2.61261098553567 |
| H | 3.05367243054174 | -3.64242308346269 | 2.53081193685719 |
| C | 2.81485739829260 | 0.55540562138653 | 1.65451550769935 |
| C | 2.26715120989134 | 1.64367137457148 | 0.98653192269855 |
| O | 0.06568941272829 | 1.54586414755890 | -2.57731633320169 |
| H | 0.18047791040899 | -0.06412097262569 | 0.55059051619646 |

| | | | |
|---|---|---|---|
| H | -1.21506934744779 | -2.09015859861683 | 0.80680089941064 |
| H | -3.25233480499689 | -3.29654655764467 | 0.10793370183255 |
| H | -4.63580374169842 | -2.42537935016012 | -0.53815850682112 |
| H | -5.14119110386238 | -3.31818270012669 | 1.73257317771829 |
| H | -4.58109766105576 | 0.02711851356723 | -0.78251030898506 |
| H | -3.17876244199854 | 2.05803913795375 | -1.03390702594544 |
| H | 2.60010173527235 | 0.53193121162103 | -2.20445337071105 |
| H | 3.56516763081629 | -1.40554148542564 | -0.99844351664427 |
| H | 2.19538150066472 | -3.12422388837843 | 1.07390364762991 |
| H | 2.87318482155242 | 0.57228753461717 | 2.73601654413098 |
| H | 1.89199833890780 | 2.50415692274495 | 1.52375660371567 |
| H | 4.25648484482051 | -1.46119984586456 | 2.62701155940221 |
| H | 4.55651379167423 | -2.26642699272894 | 1.09260290241266 |

**Conformer 3**

Summary of contributions to the inner energy U:

| | | |
|---|---|---|
| Electronic energy | ... | -1319.51318541 Eh |
| Zero point energy | ... | 0.31149781 Eh |
| Thermal vibrational correction | ... | 0.01631773 Eh |
| Thermal rotational correction | ... | 0.00141627 Eh |
| Thermal translational correction | ... | 0.00141627 Eh |
| Total thermal energy | | -1319.18253732 Eh |

Cartesian Coordinates:

| | | | |
|---|---|---|---|
| O | 0.39520447176511 | 3.54949684199034 | -2.36782852933213 |
| S | 0.05884273958828 | 2.28797413908333 | -1.80164357895413 |
| O | -1.48057251502413 | 2.42373933392714 | -1.41683518917999 |
| C | -2.09255795618086 | 1.40890139679019 | -0.64511844684412 |
| C | -2.44210219867895 | 0.20391739321054 | -1.22834179417348 |
| C | -3.04513415966387 | -0.76431488210220 | -0.43468196548838 |
| C | -3.30526617721003 | -0.53536551156076 | 0.91824449177208 |
| C | -3.88582900941422 | -1.62145056898400 | 1.78527891319358 |
| C | -2.79743665924351 | -2.51567473008998 | 2.39044139162451 |
| H | -2.11111171608969 | -1.93169960605848 | 3.00812494209542 |
| H | -3.23875306381020 | -3.29427804645792 | 3.01669679769966 |
| C | -2.95999685953537 | 0.70385494404037 | 1.46123910975903 |
| C | -2.34943897341861 | 1.68237012945550 | 0.68642337223066 |
| O | 0.72153787391817 | 2.20226992182141 | -0.35306944090656 |
| C | 1.49007079675218 | 1.07649195598199 | 0.02985609497916 |
| C | 0.87622453452249 | 0.02589393041118 | 0.68678377391522 |
| C | 1.66135074087762 | -1.03806228121182 | 1.11457834322328 |
| C | 3.03962577292950 | -1.05819685587149 | 0.89193057992824 |
| C | 3.87196560038717 | -2.24127608457436 | 1.31312743970588 |
| C | 3.96678784748231 | -3.30638062366011 | 0.21503568702044 |
| H | 4.57417466270247 | -4.15159247126116 | 0.54670553619871 |

| | | | |
| --- | --- | --- | --- |
| H | 4.42187810793601 | -2.89560895645589 | -0.68908147553484 |
| C | 3.62039389870064 | 0.02461851501790 | 0.22818384751773 |
| C | 2.85252079020046 | 1.09827404248190 | -0.20654570522521 |
| O | 0.29988473236380 | 1.07023730738126 | -2.50765841107379 |
| H | -2.23692122124791 | 0.02327226672104 | -2.27389541806672 |
| H | -3.31634807855557 | -1.71518876500117 | -0.87706956795913 |
| H | -4.56917976916752 | -2.23532362868069 | 1.19372577813488 |
| H | -4.47137591515824 | -1.17072868481720 | 2.58985680905140 |
| H | -2.21154016954026 | -3.00182473910196 | 1.60700855038904 |
| H | -3.16101865950552 | 0.90428976123264 | 2.50658863367259 |
| H | -2.06462834890886 | 2.63763211095382 | 1.10605922602147 |
| H | -0.18960840674172 | 0.03820081197948 | 0.86112337038114 |
| H | 1.19071835590449 | -1.86586704912585 | 1.63129219126054 |
| H | 2.97630036186371 | -3.68336031532753 | -0.04993187371016 |
| H | 4.68884435846161 | 0.03176566556587 | 0.04962438661271 |
| H | 3.30115074761945 | 1.93987964150504 | -0.71758656462986 |
| H | 3.43922850987276 | -2.68766259814506 | 2.21157605236810 |
| H | 4.87745066324680 | -1.90278687106332 | 1.57427330232304 |

**Conformer 4**

Summary of contributions to the inner energy U:

| | | |
| --- | --- | --- |
| Electronic energy | ... | -1319.51272808 Eh |
| Zero point energy | ... | 0.31148641 Eh |
| Thermal vibrational correction | ... | 0.01726245 Eh |
| Thermal rotational correction | ... | 0.00141627 Eh |
| Thermal translational correction | ... | 0.00141627 Eh |
| Total thermal energy | | -1319.18114667 Eh |

Cartesian Coordinates:

| | | | |
| --- | --- | --- | --- |
| O | -0.24324453108524 | 3.25182534964474 | -2.39100252789676 |
| S | -0.00637654886597 | 2.02194888543063 | -1.71452523011789 |
| O | -0.82459269324197 | 2.03582871764123 | -0.34462208250259 |
| C | -1.73570876160540 | 0.99937951886311 | -0.03361895536592 |
| C | -1.28436635179550 | -0.13055821556452 | 0.62363254730103 |
| C | -2.21013774194838 | -1.10329335922999 | 0.98087598300616 |
| C | -3.56779033203062 | -0.95547504712129 | 0.68849954497584 |
| C | -4.55370629430443 | -2.04033706116282 | 1.03716310097425 |
| C | -4.69338866001410 | -3.08086051409243 | -0.07921018743442 |
| H | -5.41293630281367 | -3.85402610527500 | 0.19960705841382 |
| H | -5.03706349578805 | -2.61544629440014 | -1.00579381194453 |
| C | -3.98158376790061 | 0.20158626421451 | 0.02542152019643 |
| C | -3.07110146917120 | 1.18606854370530 | -0.34032894400540 |
| O | 1.47794923740337 | 2.15357565438134 | -1.15827131676027 |
| C | 1.99686474551539 | 1.14839213107363 | -0.30885863329175 |
| C | 2.45569866305246 | -0.04171457428444 | -0.84480689182469 |

| | | | |
|---|---|---|---|
| C | 2.99093027534795 | -0.99227235140101 | 0.01619723938566 |
| C | 3.07473005049065 | -0.76121105109766 | 1.39109216988772 |
| C | 3.70138460375571 | -1.78079082413836 | 2.30649841124645 |
| C | 5.21556913752300 | -1.58830549427952 | 2.44335047714235 |
| H | 5.44830703744769 | -0.60268349360024 | 2.85295855782686 |
| H | 5.70920921048686 | -1.67283371859622 | 1.47256734704603 |
| C | 2.60754452648681 | 0.45656192007139 | 1.88981348821580 |
| C | 2.06382438353589 | 1.41777479641955 | 1.04637689532156 |
| O | -0.19735553699180 | 0.76770661413264 | -2.37049956556222 |
| H | -0.23447531310905 | -0.24771739746514 | 0.85122784396520 |
| H | -1.86875070436740 | -1.99160027713856 | 1.49859935072329 |
| H | -5.52983741474443 | -1.59224843730566 | 1.23718218051239 |
| H | -4.23399829971350 | -2.53790539588075 | 1.95590148147661 |
| H | -3.73606289791040 | -3.56601930515705 | -0.28284926533032 |
| H | -5.03069542710229 | 0.33846220652869 | -0.20736487299403 |
| H | -3.38998899854874 | 2.08585185913743 | -0.84977536344363 |
| H | 2.38707576823344 | -0.22351883753349 | -1.90808739704179 |
| H | 3.34868114559763 | -1.93040879772202 | -0.39056675125371 |
| H | 5.64343890056549 | -2.34174388211634 | 3.10849750480072 |
| H | 2.66228247045094 | 0.65542106566548 | 2.95326035487376 |
| H | 1.68930774352486 | 2.35714390950114 | 1.42970158255376 |
| H | 3.49828056248726 | -2.78380762212802 | 1.92374490147934 |
| H | 3.23849855114734 | -1.71376733972014 | 3.29391316544487 |

#### Conformer 5

Summary of contributions to the inner energy U:

| | | |
|---|---|---|
| Electronic energy | ... | -1319.51317367 Eh |
| Zero point energy | ... | 0.31148536 Eh |
| Thermal vibrational correction | ... | 0.01632355 Eh |
| Thermal rotational correction | ... | 0.00141627 Eh |
| Thermal translational correction | ... | 0.00141627 Eh |
| Total thermal energy | ... | -1319.18253222 Eh |

Cartesian Coordinates:

| | | | |
|---|---|---|---|
| O | -0.35126883519114 | 3.52529282865875 | -2.44731889863752 |
| S | -0.02675076516073 | 2.27213348972869 | -1.85612879531543 |
| O | -0.70430711116830 | 2.21406819499737 | -0.41317731058353 |
| C | -1.48081350415516 | 1.09779632777825 | -0.01886052951315 |
| C | -0.87843478567165 | 0.05811334831239 | 0.66539491530667 |
| C | -1.67195811003062 | -0.99552553035119 | 1.10296257593265 |
| C | -3.04735062674669 | -1.01631187731336 | 0.86303606777168 |
| C | -3.88819141263261 | -2.18938363281660 | 1.29535009357905 |
| C | -3.97505302908058 | -3.27264696193997 | 0.21454582519994 |
| H | -2.98314579745897 | -3.65730016408645 | -0.03357615912202 |

| | | | |
|---|---|---|---|
| H | -4.58863546315232 | -4.11020600334800 | 0.55415064488494 |
| C | -3.61659000324957 | 0.05540071709291 | 0.17191627900624 |
| C | -2.84017437435838 | 1.11878587085123 | -0.27284103831697 |
| O | 1.50940346419735 | 2.40742491529957 | -1.45820320298006 |
| C | 2.10779452754039 | 1.40484745760105 | -0.66004752338480 |
| C | 2.45321295837631 | 0.18512685080433 | -1.21401059857770 |
| C | 3.04046138497671 | -0.77089782543751 | -0.39379444878183 |
| C | 3.28907169199419 | -0.51518079251651 | 0.95638472518979 |
| C | 3.84948340595546 | -1.58727141445908 | 1.85365857430767 |
| C | 2.74371760270089 | -2.43863669928423 | 2.48848127561784 |
| H | 3.16955084915453 | -3.20606518339506 | 3.13875601749743 |
| H | 2.14612570643666 | -2.93690817631231 | 1.72162912772841 |
| C | 2.94967111072977 | 0.73856017544011 | 1.46915774310784 |
| C | 2.35468916440022 | 1.70500592390331 | 0.66775605311973 |
| O | -0.26637314913618 | 1.04367722562483 | -2.54381813516795 |
| H | 0.18510566376629 | 0.07102629014946 | 0.85300411871259 |
| H | -1.21054412017479 | -1.81470568264639 | 1.64128184987259 |
| H | -4.89519552843587 | -1.84323303048473 | 1.54010207750418 |
| H | -3.46647815134615 | -2.62183459955400 | 2.20577095064550 |
| H | -4.41916351516349 | -2.87597938876823 | -0.70124556353636 |
| H | -4.68266252892037 | 0.06207700431987 | -0.02037344820197 |
| H | -3.27994275595307 | 1.95188687795371 | -0.80509943651369 |
| H | 2.25680312092828 | -0.01658385236128 | -2.25740442199863 |
| H | 3.30744411982194 | -1.73340830054053 | -0.81296437801407 |
| H | 2.07118735829924 | -1.82054287190324 | 3.08780037569291 |
| H | 3.14256266614661 | 0.96013749232870 | 2.51178784987260 |
| H | 2.07412735687391 | 2.67152963560217 | 1.06376726657662 |
| H | 4.44747698906960 | -1.12562670300310 | 2.64281829554414 |
| H | 4.51738382581826 | -2.23304110592491 | 1.27881367597463 |

**Conformer 6**

Summary of contributions to the inner energy U:

| | | |
|---|---|---|
| Electronic energy | ... | -1319.51233030 Eh |
| Zero point energy | ... | 0.31182763 Eh |
| Thermal vibrational correction | ... | 0.01715931 Eh |
| Thermal rotational correction | ... | 0.00141627 Eh |
| Thermal translational correction | ... | 0.00141627 Eh |
| Total thermal energy | ... | -1319.18051082 Eh |

Cartesian Coordinates:

| | | | |
|---|---|---|---|
| O | 0.80777165708327 | 2.29053168689315 | 1.93643276589239 |
| S | 0.03935370922231 | 2.02840922177386 | 0.76606562390818 |
| O | -0.83385224526390 | 0.75526487047076 | 1.15323017773284 |
| C | -1.82284156673216 | 0.23383289296227 | 0.28447101977427 |
| C | -1.63050303851378 | -1.04912814583571 | -0.19511860667562 |

| | | | |
|---|---|---|---|
| C | -2.61774805647265 | -1.62097426555661 | -0.98876264066241 |
| C | -3.78503187147153 | -0.92397232064300 | -1.30458825748820 |
| C | -4.86913204266539 | -1.56562433398032 | -2.13094347719464 |
| C | -5.90506379192215 | -2.29512344968736 | -1.26860695699289 |
| H | -6.38939809258601 | -1.60558676097008 | -0.57341949782318 |
| H | -6.67948543579518 | -2.74739118223059 | -1.89231173053098 |
| C | -3.94580609126658 | 0.36456088049583 | -0.79090634223048 |
| C | -2.97453619721393 | 0.95188386369827 | 0.01072182163143 |
| O | 0.96097384775307 | 1.50409582710253 | -0.42047324064776 |
| C | 1.96700167453762 | 0.52861157702304 | -0.21606217299429 |
| C | 1.83998685898766 | -0.65889024078123 | -0.91437690361596 |
| C | 2.84611717071016 | -1.61081015872040 | -0.80382537163425 |
| C | 3.96907184786661 | -1.38569539806350 | -0.00576763732920 |
| C | 5.02803568679596 | -2.44522323514882 | 0.15439909463864 |
| C | 4.73362976763361 | -3.39047537176827 | 1.32435296459864 |
| H | 4.67947859550427 | -2.84073588106063 | 2.26679280580279 |
| H | 5.51605410242576 | -4.14707092898700 | 1.41737268912404 |
| C | 4.06681785351676 | -0.16792354838786 | 0.67021784987894 |
| C | 3.07571772021982 | 0.80107305525045 | 0.56702567529478 |
| O | -0.76296131248348 | 3.03758503617294 | 0.16063529307807 |
| H | -0.72791979568665 | -1.58919921374280 | 0.05348940338251 |
| H | -2.47364040536516 | -2.62500370657949 | -1.36933947336299 |
| H | -4.41908408487352 | -2.27341391710979 | -2.83098730999075 |
| H | -5.37182603396918 | -0.79996652890293 | -2.72675698647095 |
| H | -5.43614907913456 | -3.08824565074086 | -0.68161681872704 |
| H | -4.84745779758179 | 0.92103462477496 | -1.01697874631652 |
| H | -3.10858865131663 | 1.94699707432057 | 0.40866637704344 |
| H | 0.97490611159172 | -0.82648276441210 | -1.54028345195275 |
| H | 2.75505523222441 | -2.54180051079441 | -1.35023055347613 |
| H | 3.78029108791150 | -3.90437345580959 | 1.18092844502313 |
| H | 4.93760719144983 | 0.03423210022926 | 1.28220180875889 |
| H | 3.16590564161852 | 1.74571872302611 | 1.08246534585277 |
| H | 5.99780259066647 | -1.96738656270326 | 0.31243189021707 |
| H | 5.10194285259491 | -3.02598355157737 | -0.76814057551583 |

**Conformer 7**

Summary of contributions to the inner energy U:

| | | |
|---|---|---|
| Electronic energy | ... | -1319.51206854 Eh |
| Zero point energy | ... | 0.31196110 Eh |
| Thermal vibrational correction | ... | 0.01695473 Eh |
| Thermal rotational correction | ... | 0.00141627 Eh |
| Thermal translational correction | ... | 0.00141627 Eh |
| ----------------------------------------------------------------------- |  |  |
| Total thermal energy | ... | -1319.18032017 Eh |

Cartesian Coordinates:

| | | | |
|---|---|---|---|
| O | -0.97285411872280 | 3.70835180391024 | 0.75747777194869 |
| S | 0.00021071894765 | 2.99756516063088 | -0.00357566849931 |
| O | -0.68375606489150 | 2.01311349712796 | -1.04684996385019 |
| C | -1.40058042865066 | 0.85665521047147 | -0.65516377606993 |
| C | -1.08905181275173 | -0.29766544826937 | -1.35270488246262 |
| C | -1.74184244562457 | -1.47536553185346 | -1.02030187514999 |
| C | -2.69129175047779 | -1.51010480518164 | 0.00386165462523 |
| C | -3.32496746912056 | -2.81132660570803 | 0.42118771657173 |
| C | -2.48146334850448 | -3.55140877190921 | 1.46572458509019 |
| H | -2.36015702945636 | -2.94694544593396 | 2.36762493281494 |
| H | -2.95366710825348 | -4.49456845172518 | 1.74977346514811 |
| C | -2.99159346300987 | -0.32051927667607 | 0.66765118466282 |
| C | -2.35802727432169 | 0.87507469311430 | 0.34246699078384 |
| O | 0.68386071563178 | 2.01533584257177 | 1.04198127753319 |
| C | 1.40064628876306 | 0.85791792710444 | 0.65314268277271 |
| C | 1.08906621729427 | -0.29465257327051 | 1.35354976720421 |
| C | 1.74178705718566 | -1.47321265361724 | 1.02405002002638 |
| C | 2.69124558656099 | -1.51055323196176 | -0.00001324785041 |
| C | 3.32479159480985 | -2.81282860750729 | -0.41422930572447 |
| C | 2.48166976145292 | -3.55477870281544 | -1.45774665161557 |
| H | 2.95375732873645 | -4.49864180920747 | -1.73964436884051 |
| H | 2.36103632428966 | -2.95208345845048 | -2.36091761403440 |
| C | 2.99163276876748 | -0.32261663401843 | -0.66671879741740 |
| C | 2.35810419551905 | 0.87379985868484 | -0.34452804619283 |
| O | 0.97347355039301 | 3.70633255112213 | -0.76625602616723 |
| H | -0.33244605753144 | -0.27074713217840 | -2.12487130098997 |
| H | -1.49550105979555 | -2.38488510941532 | -1.55462437504395 |
| H | -3.45525558408757 | -3.45044823129638 | -0.45535054931188 |
| H | -4.31918400573670 | -2.61784981274481 | 0.83034553987560 |
| H | -1.48540172548408 | -3.77369579153466 | 1.07592691092729 |
| H | -3.73460381768883 | -0.32221036161512 | 1.45602870546465 |
| H | -2.59838068962810 | 1.78959934104219 | 0.86457286407168 |
| H | 0.33246119537842 | -0.26580957165233 | 2.12565178126615 |
| H | 1.49535269625917 | -2.38139935725049 | 1.56059187879946 |
| H | 1.48532844447029 | -3.77599720055460 | -1.06805246788360 |
| H | 3.73463802513668 | -0.32629264875681 | -1.45509768580698 |
| H | 2.59851789447607 | 1.78699814697471 | -0.86892046217895 |
| H | 3.45435277190168 | -3.45017691515251 | 0.46370497141690 |
| H | 4.31931416776362 | -2.62050917249788 | -0.82319503591355 |

(14) M. J. Frisch, G. W. Trucks, H. B. Schlegel, G. E. Scuseria, M. A. Robb, J. R. Cheeseman, G. Scalmani, V. Barone, G. A. Petersson, H. Nakatsuji, X. Li, M. Caricato, A. Marenich, J. Bloino, B. G. Janesko, R. Gomperts, B. Mennucci, H. P. Hratchian, J. V. Ortiz, A. F. Izmaylov, J. L. Sonnenberg, D. Williams-Young, F. Ding, F. Lipparini, F. Egidi, J. Goings, B. Peng, A. Petrone, T. Henderson, D. Ranasinghe, V. G. Zakrzewski, J. Gao, N. Rega, G. Zheng, W. Liang, M. Hada, M. Ehara, K. Toyota, R. Fukuda, J. Hasegawa, M. Ishida, T. Nakajima, Y.

Honda, O. Kitao, H. Nakai, T. Vreven, K. Throssell, J. A. Montgomery, Jr., J. E. Peralta, F. Ogliaro, M. Bearpark, J. J. Heyd, E. Brothers, K. N. Kudin, V. N. Staroverov, T. Keith, R. Kobayashi, J. Normand, K. Raghavachari, A. Rendell, J. C. Burant, S. S. Iyengar, J. Tomasi, M. Cossi, J. M. Millam, M. Klene, C. Adamo, R. Cammi, J. W. Ochterski, R. L. Martin, K. Morokuma, O. Farkas, J. B. Foresman, and D. J. Fox,. Gaussian 09, Revision A.02.

(15) Singh, U. C.; Kollman, P. A. An Approach to Computing Electrostatic Charges for Molecules. *J. Comput. Chem.* **1984**, *5* (2), 129–145. https://doi.org/10.1002/jcc.540050204

(16) Besler, B. H.; Merz, K. M.; Kollman, P. A. Atomic Charges Derived from Semiempirical Methods. *J. Comput. Chem.* **1990**, *11* (4), 431–439. https://doi.org/10.1002/jcc.540110404

(17) Case, D. A.; Aktulga, H. M.; Belfon, K.; Cerutti, D. S.; Cisneros, G. A.; Cruzeiro, V. W. D.; Forouzesh, N.; Giese, T. J.; Götz, A. W.; Gohlke, H.; Izadi, S.; Kasavajhala, K.; Kaymak, M. C.; King, E.; Kurtzman, T.; Lee, T.-S.; Li, P.; Liu, J.; Luchko, T.; Luo, R.; Manathunga, M.; Machado, M. R.; Nguyen, H. M.; O’Hearn, K. A.; Onufriev, A. V.; Pan, F.; Pantano, S.; Qi, R.; Rahnamoun, A.; Risheh, A.; Schott-Verdugo, S.; Shajan, A.; Swails, J.; Wang, J.; Wei, H.; Wu, X.; Wu, Y.; Zhang, S.; Zhao, S.; Zhu, Q.; Cheatham, T. E.; Roe, D. R.; Roitberg, A.; Simmerling, C.; York, D. M.; Nagan, M. C.; Merz, K. M. AmberTools. *J. Chem. Inf. Model.* **2023**, *63* (20), 6183–6191. https://doi.org/10.1021/acs.jcim.3c01153

(23) Case, D. A.; H. Metin Aktulga; Kellon Belfon; Ben-Shalom, I. Y.; Berryman, J. T.; Brozell, S. R.; Cerutti, D. S.; Cheatham, T. E.; G. Andrés Cisneros; Vinícius Wilian D Cruzeiro; Darden, T. A.; Duke, R. E.; Giambasu, G.; Gilson, M. K.; Gohlke, H.; Goetz, A. W.; Harris, R.; Izadi, S.; Izmailov, S. A.; Koushik Kasavajhala; Kaymak, M. C.; King, E.; Kovalenko, A.; Kurtzman, T.; Taisung Lee; LeGrand, S.; Pengfei Li; Lin, C.; Liu, J.; Luchko, T.; Luo, R.; Machado, M.; Man, V.; Madushanka Manathunga; Merz, K. M.; Yinglong Miao; Mikhailovskii, O.; Monard, G.; Nguyen, H.; O’Hearn, K. A.; Onufriev, A.; Pan, F.; Pantano, S.; Ruxi Qi; Rahnamoun, A.; Roe, D. R.; Roitberg, A.; Sagui, C.; Schott-Verdugo, S.; Akhil Shajan; Shen, J.; Simmerling, C. L.; Skrynnikov, N. R.; Smith, J.; Swails, J.; Walker, R. C.; Wang, J.; Junmei Wang; Haixin Wei; Wolf, R. M.; Xiongwu Wu; Yeyue Xiong; Xue, Y.; York, D. M.; Shiji Zhao; Kollman, P. A. Amber 2022, 2022.

(24) Case, D. A.; Cerutti, D. S.; Cruzeiro, V. W. D.; Darden, T. A.; Duke, R. E.; Ghazimirsaeed, M.; Giambaşu, G. M.; Giese, T. J.; Götz, A. W.; Harris, J. A.; Kasavajhala, K.; Lee, T.-S.; Li, Z.; Lin, C.; Liu, J.; Miao, Y.; Salomon-Ferrrer, R.; Shen, J.; Snyder, R.; Swails, J.; Walker, R.

C.; Wang, J.; Wu, X.; Zeng, J.; Cheatham Iii, T. E.; Roe, D. R.; Roitberg, A.; Simmerling, C.; York, D. M.; Nagan, M. C.; Merz, K. M. Recent Developments in Amber Biomolecular Simulations. *J. Chem. Inf. Model.* **2025**, *65* (15), 7835–7843. https://doi.org/10.1021/acs.jcim.5c01063
